# Remodeling the tumor dendritic cell compartment with FLT3L mRNA enhances therapeutic mRNA cancer vaccination

**DOI:** 10.64898/2026.12.18.775201

**Authors:** Ross W. Ward, Guillaume Mestrallet, Aubrey Houser, Xinying Ge, Raphael Mattiuz, Frederika Rentzeperis, Eliana Katzin, Aparna Ananthanarayanan, Miriam Merad, Nicolas Vabret, Andrew Ji, Sreekumar Balan, Nina Bhardwaj

**Affiliations:** Department of Medicine, Division of Hematology and Medical Oncology, Tisch Cancer Center, Icahn School of Medicine, Mount Sinai Hospital, New York, NY, USA; Kimberly and Eric J. Waldman Department of Dermatology, Icahn School of Medicine at Mount Sinai, New York City, NY, USA; Marc and Jennifer Lipschultz Precision Immunology Institute, Icahn School of Medicine at Mount Sinai, New York, NY, USA; Department of Immunology and Immunotherapy, Icahn School of Medicine at Mount Sinai, New York, NY, USA; Parker Institute for Cancer Immunotherapy, San Francisco, CA, USA

**Author notes:** Equal contribution (Sreekumar Balan, Nina Bhardwaj).

## Abstract

mRNA cancer vaccination can elicit potent tumor-reactive T cell responses, yet the induction of these responses remains variable and does not necessarily translate into effective therapeutic immunity against established tumors. Dendritic cell (DC) abundance and function, particularly those of conventional type 1 DCs (cDC1s), are frequently compromised within the tumor microenvironment, potentially limiting antitumor immunity and responsiveness to vaccination. Here, we investigated whether therapeutic remodeling of the intratumoral DC compartment could enhance mRNA cancer vaccination. Intratumoral delivery of FLT3L mRNA in lipid nanoparticles promoted cDC1-dependent antitumor immunity, with therapeutic activity across multiple tumor models. Spatial profiling identified preferential cDC1–CD8⁺ T cell associations and IFN-responsive immune neighborhoods in profiled FLT3L-treated tumors. Interestingly, local FLT3L mRNA delivery provided greater antitumor activity than recombinant FLT3L despite more limited peripheral DC expansion. Systematic comparison of clinically relevant mRNA vaccination strategies revealed distinct effects of formulation, nucleoside modification, and administration route on antigen-specific immunity and therapeutic efficacy. Crucially, combination of local FLT3L mRNA delivery with tumor-directed mRNA vaccination significantly prolonged survival compared with vaccination alone, without an apparent increase in intratumoral vaccine-specific CD8⁺ T cell frequency. Together, these findings highlight the therapeutic potential of remodeling the tumor DC compartment and support the integration of DC-directed interventions into mRNA cancer vaccination strategies against established tumors.

**One-sentence summary:** Intratumoral FLT3L mRNA delivery remodels the dendritic cell compartment and enhances therapeutic cancer vaccination against established tumors.

## Introduction

Cancer vaccines can elicit potent tumor-reactive T cell responses and have shown promising clinical activity in the adjuvant setting, including in combination with immune checkpoint blockade (ICB) (Long et al., 2026; Rojas et al., 2023; Weber et al., 2024). However, translating these responses into durable tumor control in advanced disease remains challenging. This reflects the multiple barriers separating systemic immune priming from effective immunity within tumors. Vaccine-induced T cells must traffic to tumors, recognize cognate antigen, and receive signals that sustain their expansion, cytotoxicity, and survival. DCs are pivotal at several of these steps, coordinating antigen presentation, interactions between innate and adaptive immunity, and maintenance of T cell immunity (Ward et al., 2026; Wculek et al., 2020). Thus, both the efficiency with which vaccines engage DCs and the availability and organization of DC populations within the TME may influence therapeutic efficacy.

mRNA provides a promising and flexible platform for cancer vaccination, but clinically advanced vaccines have adopted distinct approaches to antigen delivery. Lipid nanoparticle (LNP)-formulated mRNA vaccines such as mRNA-4157/V940 are administered intramuscularly (Weber et al., 2024), whereas mRNA-lipoplex (LPX) vaccines were developed for intravenous delivery and systemic targeting of antigen-presenting cell (APC)-rich compartments (Kranz et al., 2016). These approaches differ in formulation, route of administration, and resulting biodistribution, while clinical comparisons are confounded by differences in antigen selection, tumor type, disease setting, and concomitant therapy. Direct comparison under matched experimental conditions may therefore identify shared and platform-specific principles governing mRNA vaccination.

An unresolved question is the contribution of and division of labor between APCs for optimal immunity following mRNA vaccination. Type 1 conventional DCs (cDC1s) are specialized for cross-presentation of cellular antigens and are critical for CD8 T cell priming in many tumor settings (Spranger et al., 2017; Ward et al., 2026). Consistent with a role in mRNA vaccination, BNT162b2-induced CD8 T cell responses were reduced in *Batf3*-deficient mice lacking cDC1s (Li et al., 2022). However, recent studies have challenged the notion that cDC1s are universally required for CD8⁺ T cell priming by mRNA–LNP vaccines. Jo et al., (2026) demonstrated that cDC1s and cDC2s can support antigen-specific CD8⁺ T cell priming independently of WDFY4-mediated cross-presentation, with MHC-I cross-dressing providing an alternative antigen-presentation pathway. Similarly, Muro et al., (2026) identified migratory cDC2s as prominent mediators of antigen presentation following intramuscular mRNA–LNP vaccination. Furthermore, direct expression of vaccine-encoded antigen within professional APCs is not necessarily required for T cell priming, with antigen expression by non-immune cells shown to contribute to vaccine-induced immunity (Marks et al., 2026). Together, these findings highlight the flexibility of the cellular and molecular pathways supporting mRNA vaccine-induced immunity.

Importantly, the contribution of cDC1s to antitumor immunity extends beyond initial T cell priming. Within tumors, cDC1s support the recruitment and local restimulation of tumor-reactive CD8⁺ T cells and contribute to the maintenance of functional antitumor responses, while also facilitating broader tumor antigen recognition in therapeutic settings (Garris et al., 2018; Lai et al., 2020; Meiser et al., 2023; Spranger et al., 2017; Ward et al., 2026). Although alternative antigen-presentation pathways can support robust vaccine-induced CD8⁺ T cell responses, immunological memory, and protective antitumor immunity, their ability to support optimal therapeutic immunity against established, antigenically heterogeneous tumors remains less well understood. Thus, while cDC1s may be dispensable for initial CD8⁺ T cell priming under certain vaccination conditions, their availability and function may nevertheless influence the magnitude, functional quality, and durability of vaccine-induced antitumor responses. cDC1 spatial organization is also increasingly recognized as functionally important as cDC1s can form multicellular niches with CD8 T cells that support local T cell activation and are associated with protective antitumor immunity (Mattiuz et al., 2026; Meiser et al., 2023; Piot et al., 2025). Increasing cDC1 availability may therefore represent a means of improving antitumor vaccination even when other DC populations can compensate during initial priming. FMS-like tyrosine kinase 3 ligand (FLT3L), a key regulator of DC development, can expand multiple hematopoietic cell subsets, including conventional DC populations. FLT3L-mediated DC expansion has previously enhanced responses to immunotherapy and formed the basis of in situ vaccination strategies when coupled with local DC activation (Hammerich et al., 2019; Salmon et al., 2016). Recombinant FLT3L administration has also been shown to enhance the immunogenicity and therapeutic activity of intranodal RNA vaccination (Kreiter et al., 2011).

Recombinant FLT3L-based approaches generally require repeated protein administration and have frequently been combined with additional stimuli to promote DC activation (Bhardwaj et al., 2020). Local delivery of FLT3L-encoding mRNA offers an alternative approach by enabling FLT3L production at the tumor site, while preserving the modularity and tunability of the mRNA platform and potentially leveraging the intrinsic immunostimulatory properties of RNA formulations to modulate DC activation and function. Recent studies combining FLT3L-encoding mRNA with additional immunostimulatory mRNAs further illustrate the therapeutic potential of RNA-based approaches to mobilize and activate intratumoral DCs (Gazzillo et al., 2026; Hou et al., 2025). However, whether local FLT3L mRNA-mediated remodeling of the tumor DC compartment can complement peripheral antigen-directed mRNA vaccination and improve therapeutic efficacy remains less well understood.

Here, we investigated whether remodeling the tumor DC compartment through intratumoral FLT3L mRNA/LNP delivery could enhance therapeutic mRNA cancer vaccination. Intratumoral FLT3L mRNA/LNP demonstrated therapeutic activity across multiple tumor models and promoted antitumor immunity associated with increased intratumoral cDC1 and CD8⁺ T cell density and increased frequencies of tumor antigen-specific CD8⁺ T cells. Experiments in *Batf3*-deficient mice supported a critical contribution of cDC1s to FLT3L-mediated tumor control. Complementary spatial profiling revealed non-random cDC1–CD8⁺ T cell organization and associated IFN-responsive immune states within individual tumors. Notably, intratumoral FLT3L mRNA/LNP reduced tumor burden more effectively than recombinant FLT3L under a matched administration schedule, despite more limited peripheral DC expansion. Systematic comparison of mRNA vaccination strategies further revealed that the magnitude of vaccine-induced antigen-specific CD8⁺ T cell responses did not consistently correspond to therapeutic efficacy. Importantly, combining intratumoral FLT3L mRNA/LNP with intramuscular antigen-directed mRNA vaccination significantly prolonged survival compared with vaccination alone, without an apparent increase in intratumoral HSF2-specific CD8⁺ T cell frequency. Together, these findings highlight the importance of looking beyond the magnitude of vaccine-induced immunity and identify local DC remodeling as a complementary therapeutic strategy for enhancing mRNA cancer vaccination.

## Results

### Intratumoral FLT3L mRNA/LNP suppresses tumor growth across multiple tumor models

Achieving effective therapeutic control of established solid tumors remains a major challenge for current immunotherapeutic approaches. As such, we first investigated whether intratumoral delivery of FLT3L-encoding mRNA/LNPs (Supp Fig. 1A-B) could generate antitumor activity in established tumors. In mice challenged subcutaneously (SC) with B16F10 melanoma, intratumoral administration of FLT3L mRNA/LNP after tumors reached approximately 3 mm in diameter inhibited tumor growth at doses of 1 µg or higher compared with vehicle control (VC) treatment (Fig. 1A). We next assessed whether repeated dosing could enhance therapeutic efficacy and found that three intratumoral administrations of FLT3L mRNA–LNPs (2.5 µg per dose) improved survival compared with a single administration, supporting the selection of a three-dose regimen administered at 4-day intervals for subsequent experiments (Fig. 1B and Supp Fig. 1C). We additionally evaluated therapeutic activity when treatment was initiated at tumor diameters of 4, 6, or 8 mm, identifying a cut off in efficacy between 4-6mm (Supp Fig. 1D). Subsequent monotherapy experiments used treatment on days 0, 4, and 8 relative to the first dose, with immune profiling on day 10 where indicated (Fig. 1C).

**Figure 1.**
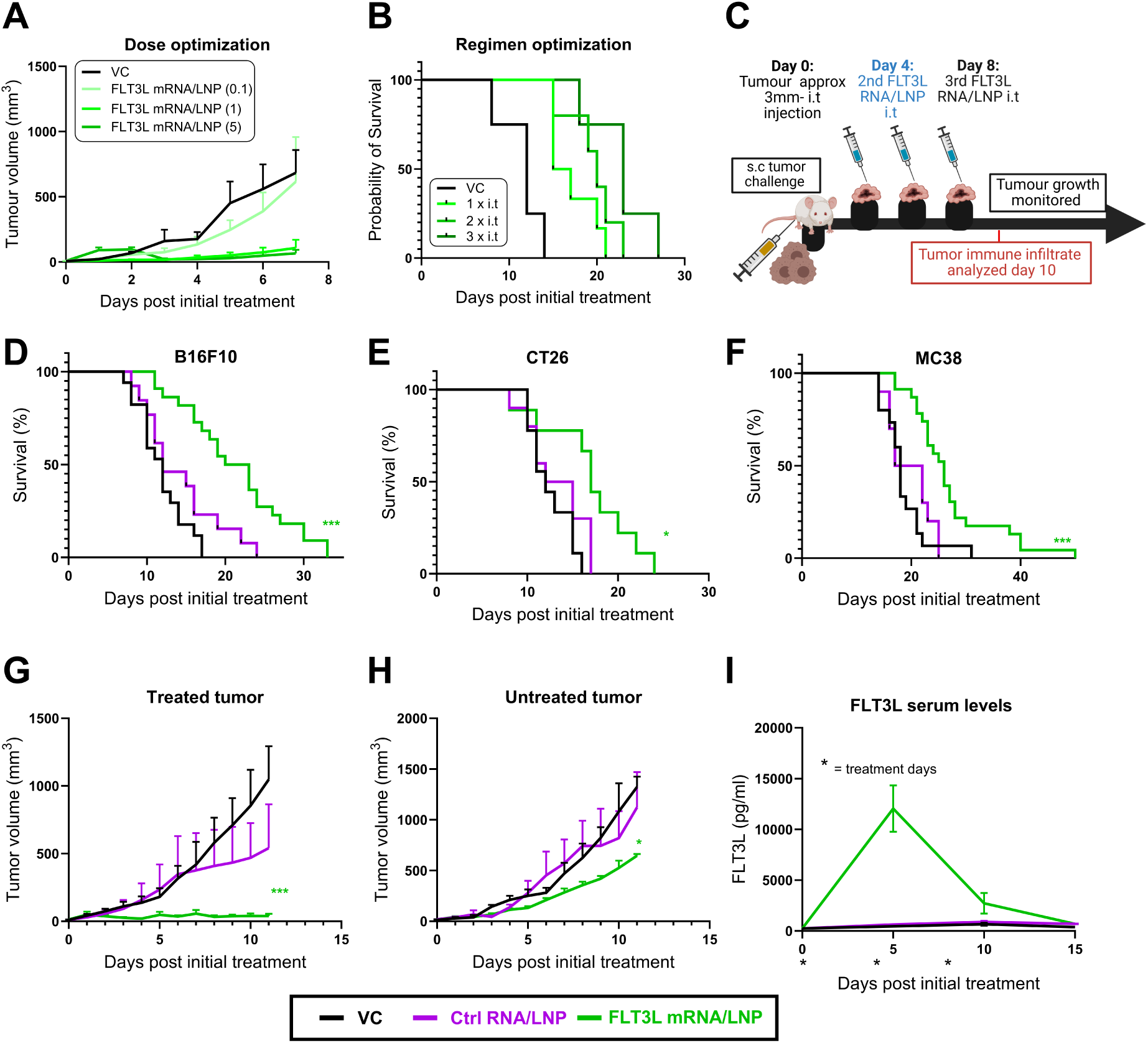
Intratumoral FLT3L mRNA/LNP treatment suppresses tumor growth across multiple tumor models. (A) Dose optimization of intratumoral FLT3L mRNA/LNP in B16F10 tumor-bearing mice. Tumor growth following treatment with vehicle control (VC) or FLT3L mRNA/LNP at 0.1, 1, or 5 µg per dose is shown. (B) Optimization of FLT3L mRNA/LNP treatment frequency. Survival of tumor-bearing mice receiving VC or one, two, or three intratumoral administrations of FLT3L mRNA/LNP (2.5ug per dose). (C) Schematic of the treatment regimen used for subsequent studies. Mice bearing established subcutaneous tumors of approximately 3 mm received intratumoral treatment on days 0, 4, and 8. Tumor growth was monitored longitudinally, with tumor immune infiltrates analyzed on day 10 where indicated. (D– F) Survival of mice bearing (D) B16F10, (E) CT26, or (F) MC38 tumors following treatment with VC, control mRNA/LNP, or FLT3L mRNA/LNP. (G,H) B16F10 tumor growth in a bilateral tumor model showing growth of the (G) directly treated tumor and (H) contralateral untreated tumor following VC, control mRNA/LNP, or FLT3L mRNA/LNP treatment. (I) Serum FLT3L concentrations following intratumoral treatment. Asterisks below the x axis indicate treatment days. Data are presented as mean ± SEM where applicable. Statistical analyses: (D–F) Kaplan–Meier survival curves were compared using the log-rank (Mantel–Cox) test, with pairwise comparisons between vehicle control (VC) and treatment groups. (G,H) Tumor-growth data were analyzed using one-way ANOVA at final timepoint. Each point represents one mouse. Data are presented as mean ± SEM. Statistical significance: P < 0.05, P < 0.01, P < 0.001. Statistical significance is indicated as shown in the figure.

A three-dose regimen of FLT3L mRNA–LNPs (2.5µg per dose) prolonged survival in mice challenged with SC B16F10, CT26, and MC38 tumors (Fig. 1D–F, Supp Fig. 1E–G). Importantly, this degree of protection was not observed in mice treated under the same regimen with a control mRNA/LNP containing a noncoding FLT3L sequence in which all potential start codons were mutated. Thus, localized delivery of FLT3L mRNA/LNP generated antitumor activity across tumors with distinct tissue origins, immunological characteristics and genetic backgrounds.

We next examined whether the effects of intratumoral FLT3L mRNA/LNP extended beyond the injected lesion. In mice bearing bilateral B16F10 tumors, treatment inhibited growth of the injected tumor and delayed growth of the contralateral untreated tumor, with a larger effect at the injected site (Fig. 1G,H). Serum FLT3L concentrations increased markedly following treatment before declining at later time points (Fig. 1I). Additionally, serum analyte analysis showed no treatment associated abnormalities in markers of hepatic injury (ALT, AST), renal function (BUN, creatinine), or biliary injury (ALP, GGT) following intratumoral FLT3L mRNA/LNP treatment (Supp Fig. 1H–J).

Finally, we examined whether modification of the FLT3L construct itself could further improve therapeutic activity. We designed (1) an FLT3L construct containing only the ectodomain (Ecto) to promote cellular release and (2) an FLT3L ectodomain construct fused to the C-terminus of murine albumin (Alb) aiming to prolong systemic exposure. Both FLT3L-Ecto and FLT3L-Alb constructs delayed tumor progression relative to vehicle treatment, with FLT3L-Alb producing the greatest survival benefit in the experiment shown (Supp Fig. 1K,L). These data suggest that construct design may provide an additional means of tuning FLT3L exposure and therapeutic activity. Together, these findings demonstrate the therapeutic efficacy of intratumoral FLT3L mRNA–LNP delivery across multiple tumor models and highlight its potential to elicit antitumor effects extending beyond the locally treated lesion.

### FLT3L mRNA/LNP remodels the tumor immune compartment and promotes cDC1-dependent antitumor immunity

Having established the therapeutic efficacy of FLT3L mRNA–LNP treatment across multiple tumor models, we next investigated its effects on the tumor immune microenvironment to better understand the cellular mechanisms underlying its antitumor activity. Using the B16F10 melanoma model, we performed a detailed immunophenotypic analysis of tumors following intratumoral treatment with vehicle, control mRNA–LNPs, or FLT3L mRNA–LNPs, as outlined in Fig. 1C. Consistent with the longitudinal tumor-growth studies, tumors from FLT3L mRNA–LNP treated mice were significantly smaller at the time of analysis (Day 10 post initial treatment) than those from controls (Fig. 2A). Although total immune cell infiltration and DC abundance showed numerical increases following FLT3L mRNA–LNP treatment, these differences did not reach statistical significance (Fig. 2B,C). However, analysis of individual DC subsets revealed a more selective remodeling of the intratumoral DC compartment. While cDC2 abundance remained largely unchanged, FLT3L mRNA–LNP treatment significantly increased intratumoral cDC1 abundance (Fig. 2D,E). pDCs were also significantly increased (Fig. 2F). Together, these findings indicate that local FLT3L mRNA–LNP delivery preferentially expands specific DC subsets within the tumor microenvironment, particularly cDC1s and pDCs, rather than inducing a uniform increase in overall immune-cell infiltration.

**Figure 2.**
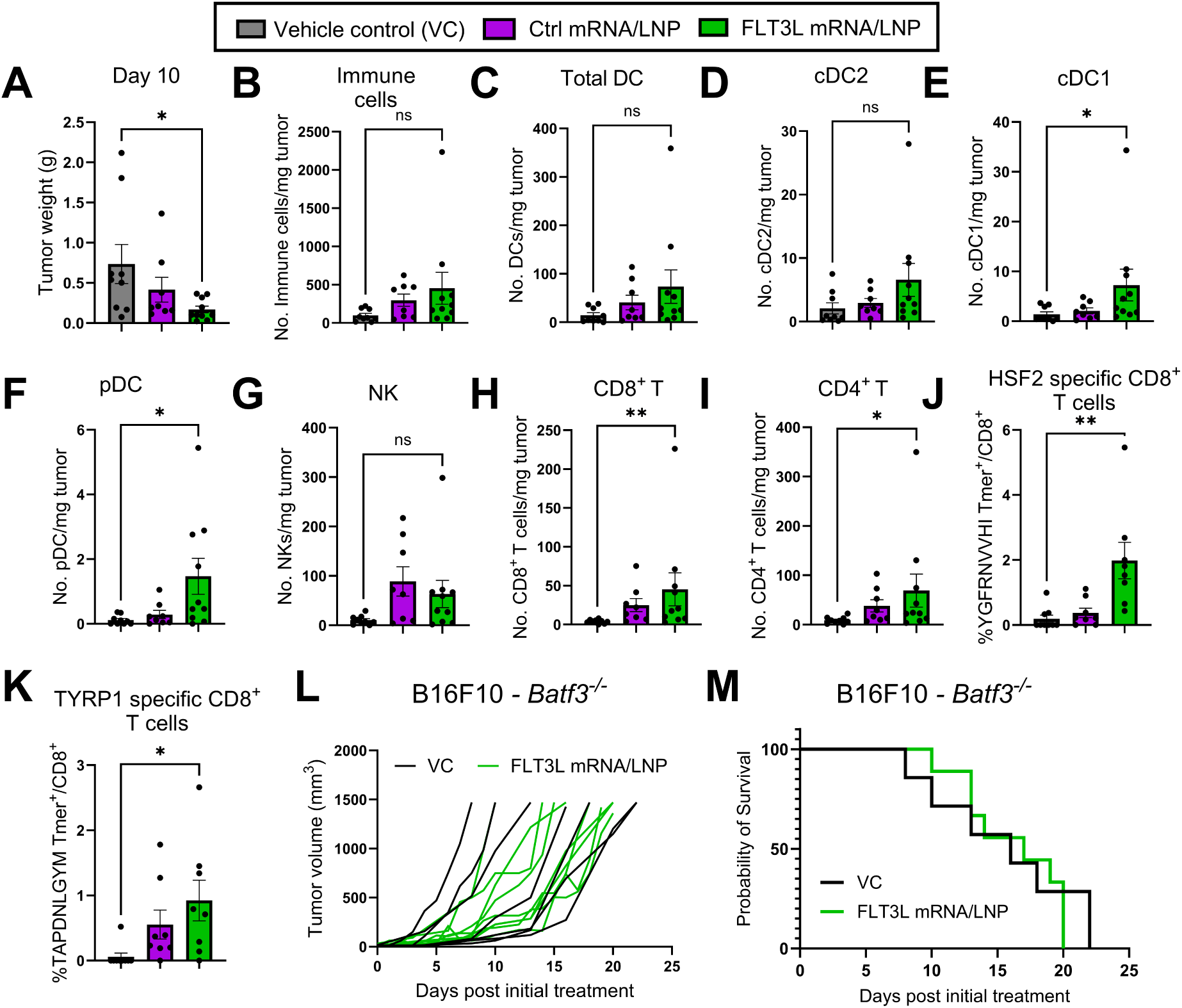
FLT3L mRNA/LNP remodels the tumor immune compartment and promotes cDC1-dependent antitumor immunity. B16F10 tumor-bearing mice were treated intratumorally with vehicle control (VC), control mRNA/LNP, or FLT3L mRNA/LNP, and tumors were collected on day 10 for immune profiling. (A) Tumor weight at the time of analysis. (B–I) Abundance of intratumoral immune populations, including (B) total immune cells, (C) total conventional dendritic cells (DCs), (D) cDC2s, (E) cDC1s, (F) plasmacytoid DCs (pDCs), (G) NK cells, (H) CD8⁺ T cells, and (I) CD4⁺ T cells. Cell numbers are shown normalized to tumor mass as indicated. (J,K) Frequency of tumor-antigen-specific CD8⁺ T cells detected by tetramer staining for (J) HSF2 and (K) TYRP1. (L,M) Requirement for cDC1s for FLT3L mRNA/LNP-mediated therapeutic activity. B16F10 tumors were established in *Batf3^−^*^/−^ mice and treated with VC or FLT3L mRNA/LNP. (L) Individual tumor growth curves and (M) survival. Statistical analyses: (A-K) The abundance of immune cells between treatment groups was compared using Kruskal Wallis test followed by Dunn’s multiple comparison. Each point represents one mouse. Data are presented as mean ± SEM. Statistical significance: P < 0.05, P < 0.01, P < 0.001, ns – not significant.

FLT3L mRNA/LNP treatment did not significantly increase intratumoral NK-cell abundance relative to vehicle (Fig. 2G) but increased CD8⁺ and CD4⁺ T cell densities within the tumor (Fig. 2H,I). Extended profiling identified increased intratumoral monocyte numbers per mg tumor, while macrophage and B-cell measurements did not differ significantly from VC (Supplementary Fig. 2A–C). Control mRNA/LNP-treated tumors also showed numerical, non-significant increases in NK- and T cell abundance, consistent with a potential contribution from the delivery platform itself. No significant differences between groups were detected in the frequencies of the measured tumor-draining lymph node (tdLN) populations or splenic cDC subsets at the time point examined (Supplementary Fig. 2D–K).

We next investigated whether the increased frequency of intratumoral CD8^+^ T cells following FLT3L mRNA–LNP treatment was accompanied by an enhanced tumor antigen-specific T cell response that could contribute to tumor control. Using peptide–MHC tetramer staining, we observed significantly increased frequencies of CD8^+^ T cells recognizing the B16-associated HSF2 neoepitope (Finnigan et al., 2024) and the tumor-associated antigen TYRP1 in FLT3L mRNA–LNP-treated tumors (Fig. 2J,K). Importantly, these findings demonstrate that intratumoral FLT3L mRNA/LNP delivery can enhance endogenous tumor antigen-specific immunity in the absence of exogenous antigen administration. This response was accompanied by increased intratumoral cDC1 abundance, without significant changes in cDC frequencies within the tdLN at the time point examined (Supplementary Fig. 2D,E). Together, these observations highlight the potential of local DC remodeling to augment endogenous antitumor T cell responses and thereby contribute to therapeutic tumor control.

Given the established critical role of conventional type 1 dendritic cells (cDC1s) in antitumor immunity, together with our observation that FLT3L mRNA–LNP treatment increased intratumoral cDC1 abundance and the frequency of tumor antigen-specific CD8+ T cells, we next investigated whether cDC1s were required for the observed therapeutic efficacy. To address this, we evaluated the antitumor activity of FLT3L mRNA–LNP treatment in *Batf3^−/−^* mice, which are deficient in cDC1 development. In contrast to the therapeutic benefit observed in wild-type mice, FLT3L mRNA–LNP treatment failed to significantly delay tumor growth or prolong survival in *Batf3^−/−^* mice compared with vehicle-treated controls (Fig. 2L,M). Together, these findings establish a critical role for cDC1s in mediating the antitumor efficacy of intratumoral FLT3L mRNA–LNP therapy, despite the latter’s broader effects on the tumor immune microenvironment.

### FLT3L mRNA/LNP is associated with spatial reorganization of cDC1s and cytotoxic lymphocytes within tumors

We next performed multiplexed error-robust fluorescence in situ hybridization (MERFISH) profiling of B16F10 tumors treated with vehicle control (VC), control mRNA/LNP (NC), or FLT3L mRNA/LNP (FL), and examined the local cellular neighborhoods surrounding cDC1s.

The fraction of cDC1s with at least one CD8⁺ T cell within 50 µm was 12.7% in VC, 23.4% in NC, and 60.9% in FL (Fig. 3A). In the FL tumor, 27.2% of cDC1s had both CD8⁺ T cell and NK-cell neighbors (Supplementary Fig. 3A). cDC2s also had CD8⁺ T cell neighbors, at frequencies of 11.5%, 21.6%, and 41.2% in VC, NC, and FL, respectively (Supplementary Fig. 3B).

**Figure 3.**
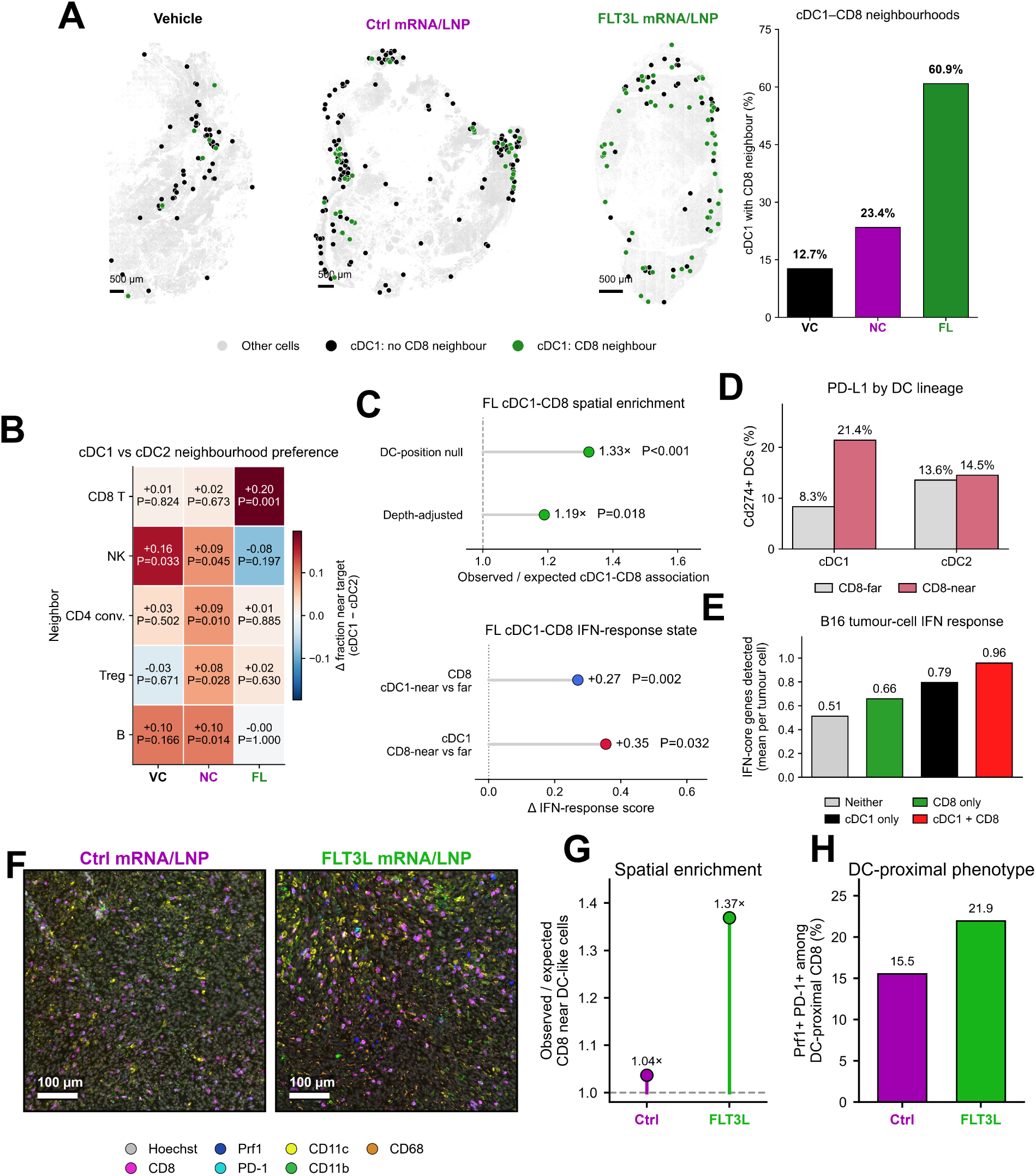
cDC1–CD8 spatial organization in FLT3L mRNA/LNP-treated tumors. (A) Spatial distribution of cDC1s in vehicle control (VC), control mRNA/LNP (NC), and FLT3L mRNA/LNP (FL) B16 tumors. cDC1s were classified according to the presence (green) or absence (black) of at least one CD8⁺ T cell within 50µm. Other cells are shown in grey. Bar graphs indicate the percentage of cDC1s with a CD8⁺ T cell neighbor in each tumor. Scale bars, 500µm. (B) Difference in the fraction of cDC1s versus cDC2s with the indicated lymphocyte population within 50µm. Positive values indicate greater association with cDC1s, while negative values indicate greater association with cDC2s. (C) Top, observed/expected cDC1–CD8 association in the FL tumor under the conventional-DC-position null model and following adjustment for distance from the tumor margin. Bottom, differences in IFN-response core scores between cDC1-proximal and -distal CD8⁺ T cells and between CD8-proximal and -distal cDC1s. The IFN-response core comprised *Irf1, Irf7, Stat1, Stat2*, and *Isg15*. (D) Frequency of *Cd274* (PD-L1) transcript positive cDC1s and cDC2s according to CD8⁺ T cell proximity in the FL tumor. (E) IFN-response burden in B16 tumor cells classified according to the presence of cDC1s and/or CD8⁺ T cells within 50µm. IFN-response burden was defined as the number of detected genes from the five-gene IFN-response core, expressed as the mean number of positive genes per tumor cell. (F) Representative CyCIF images from control mRNA/LNP- and FLT3L mRNA/LNP-treated MC38 tumors. Channels shown are Hoechst, CD8, Prf1, PD-1, CD11c, CD11b, and CD68. Scale bars, 100 µm. (G) Observed/expected enrichment of CD8⁺ T cells within 50µm of DC-like cells in MC38 tumors. (H) Frequency of Prf1⁺PD-1⁺ cells among DC-proximal CD8⁺ T cells in control and FLT3L-treated MC38 tumors. DC-like cells were defined as CD11c⁺CD68⁻CD8⁻ and CD8⁺ cells as CD8⁺CD11c⁻. Statistical analyses: (B) Differences in cDC1 and cDC2 neighborhood frequencies were assessed using 10,000 two-sided permutations of DC-lineage identities among fixed conventional DC positions, preserving the observed lineage counts and target cell locations. (C) Observed/expected cDC1–CD8 spatial enrichment was assessed using 10,000 one-sided DC-lineage permutations, with a separate depth-stratified analysis accounting for distance from the tumor margin. (G) DC–CD8 spatial enrichment was assessed using 10,000 one-sided within-tumor permutations, with DC-like-cell positions held fixed and CD8 identities randomized among eligible non-DC cells. MERFISH and CyCIF analyses were performed on one tumor per treatment condition. Permutation tests therefore assess spatial organization within individual tumors.

To determine whether this organization reflected a preferential relationship between CD8⁺ T cells and cDC1s rather than conventional DCs more generally, we compared the frequency with which lymphocyte populations were found in the vicinity of cDC1s versus cDC2s. Within the three profiled tumors, cDC1-selective association with CD8⁺ T cells was most pronounced in the FLT3L-treated tumor, whereas little or no corresponding cDC1 preference was observed in the vehicle or control mRNA/LNP tumors (Fig. 3B). Notably, this preferential association was selective for CD8⁺ T cells rather than cytotoxic lymphocytes more generally. Although NK cells were also present within cDC1 neighborhoods (Supplementary Fig. 3A), no corresponding preference for cDC1s over cDC2s was detected for NK cells, conventional CD4⁺ T cells, regulatory T cells, or B cells. These findings suggest that the spatial organization observed within the profiled FLT3L-treated tumor reflects a selective association between cDC1s and CD8⁺ T cells rather than a generalized accumulation of lymphocytes around cDC1s. Broader macrophage-like and monocyte-like neighborhood measurements are shown separately (Supplementary Fig. 3C).

We next tested whether cDC1s were preferentially associated with CD8⁺ T cells beyond what would be expected from the overall spatial distribution of cDCs. To do this, we randomly reassigned cDC1 and cDC2 identities among their existing positions while preserving the number of each DC subset and the locations of CD8⁺ T cells. In the FLT3L-treated tumor, the observed frequency of cDC1s with a CD8⁺ T cell neighbor within 50 µm was 1.33-fold higher than expected under this randomization model (Fig. 3C). This enrichment remained evident after accounting for distance from the tumor margin (1.19-fold), supporting a preferential spatial association between cDC1s and CD8⁺ T cells within the profiled tumor.

We next asked whether cDC1-CD8 proximity was associated with altered cellular state. CD8⁺ T cells located near cDC1s displayed a higher IFN-response score than spatially distal CD8⁺ T cells (Δ score = +0.27, P = 0.002). Likewise, cDC1s located near CD8⁺ T cells exhibited an increased IFN-response state compared with distal cDC1s (Δ score = +0.35, P = 0.032) (Fig. 3C). The core gene set comprised *Irf1, Irf7, Stat1, Stat2*, and *Isg15*. Extended analyses show IFN-associated state within both DC lineages (Supplementary Fig. 3D,E). However gene scores were standardized within DC lineage, their absolute values cannot be used to rank responsiveness between cDC1s and cDC2s. These observations show that cDC1-CD8 spatial organization occurs preferentially within locally IFN-responsive immune niches. It is worth noting that the analysis does not establish whether IFN signaling precedes niche formation or is generated or amplified by cellular interactions within the niche.

Proximity to CD8⁺ T cells was also associated with increased expression of the IFN-responsive immune-regulatory molecule PD-L1 (*Cd274*) by cDC1s. *Cd274*-positive cells comprised 21.4% of CD8-proximal cDC1s compared with 8.3% of CD8-distal cDC1s, whereas PD-L1 expression differed little between CD8-proximal and -distal cDC2s (14.5% and 13.6%, respectively) (Fig. 3D). We next examined the transcriptional state of neighboring tumor cells. Tumor cells located in neighborhoods containing both cDC1s and CD8⁺ T cells exhibited the highest IFN-response burden, exceeding that observed in tumor cells associated with CD8⁺ T cells alone, cDC1s alone, or neither population (Fig. 3E). Together, these findings identify cDC1-CD8 neighborhoods as sites of heightened local IFN-associated immune activity.

To determine whether increased DC–CD8 spatial association was also apparent in a separate tumor model using an orthogonal imaging approach, we performed cyclic immunofluorescence (CyCIF) analysis of MC38 tumors treated with control or FLT3L mRNA/LNP (Fig. 3F). In the profiled FLT3L-treated tumor, CD8⁺ T cells exhibited a 1.37-fold enrichment within 50 µm of DC-like cells relative to random expectation, compared with 1.04-fold in the control mRNA/LNP tumor (Fig. 3G). Among DC-proximal CD8⁺ T cells, the Prf1⁺PD-1⁺ fraction was 21.9% in FL and 15.5% in NC (Fig. 3H). The full Prf1/PD-1 phenotype distribution is shown in Supplementary Fig. 3F. As MERFISH and CyCIF were performed on one tumor per condition, these analyses establish non-random spatial organization within individual tumors. Consistent with an upregulation of coinhibitory molecules on DCs and T cells in treated tumors, FLT3L mRNA/LNP combined with anti-PD-1 produced the greatest survival benefit and the longest surviving animals in a separate experiment (Supp Fig. 4A,B).

**Figure 4.**
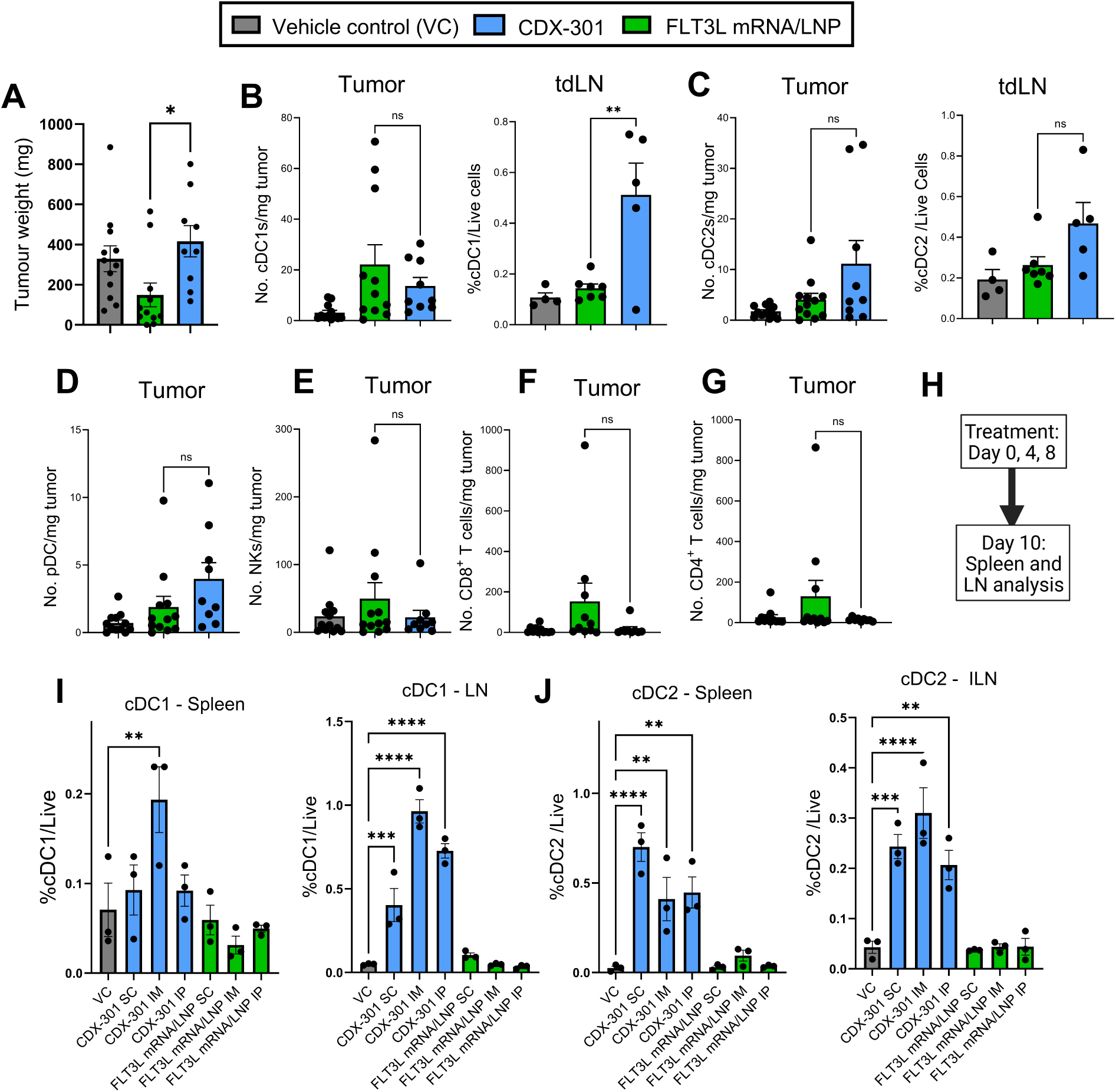
FLT3L mRNA/LNP provides greater antitumor activity than recombinant FLT3L protein under a matched dosing schedule despite more limited peripheral DC expansion. For (A–G), tumor-bearing mice were treated with vehicle control (VC), FLT3L mRNA/LNP, or recombinant FLT3L protein (CDX-301). (A) Tumor weight at the immune-profiling endpoint. (B) cDC1 abundance in the tumor, expressed as number of cDC1s per mg tumor, and frequency of cDC1s among live cells in the tumor-draining lymph node (tdLN). (C) cDC2 abundance in the tumor and frequency of cDC2s among live cells in the tdLN. (D-G) Intratumoral abundance of (D) plasmacytoid DCs (pDCs), (E) NK cells, (F) CD8⁺ T cells, and (G) CD4⁺ T cells. (H) Experimental schematic for analysis of peripheral DC expansion. Mice received treatment on days 0, 4, and 8, and spleens and lymph nodes were collected on day 10. (I) Frequency of cDC1s in the spleen and lymph node following subcutaneous (SC), intramuscular (IM), or intraperitoneal (IP) administration of CDX-301 or FLT3L mRNA/LNP. (J) Frequency of cDC2s in the spleen and lymph node following SC, IM, or IP administration of CDX-301 or FLT3L mRNA/LNP. Statistical analyses: (A-G) The abundance of immune cells between treatment groups was compared using Kruskal Wallis test followed by Dunn’s multiple comparison. (I-J) The abundance of immune cells between treatment groups was compared using one-way ANOVA followed by Dunnett’s multiple comparison. Data are shown as individual mice with mean ± SEM where applicable. Statistical significance is indicated in the figure; ns, not significant.

Collectively, these spatial analyses suggest that FLT3L-mediated remodeling of the intratumoral DC compartment may extend beyond changes in cell abundance to include the organization of DC– CD8⁺ T cell neighborhoods associated with IFN-responsive transcriptional programs and distinct immune phenotypes.

### Local FLT3L mRNA/LNP delivery provides greater therapeutic activity than recombinant FLT3L protein under a matched dosing schedule

Having established that FLT3L mRNA/LNP expands intratumoral DC populations and promotes cDC1-dependent antitumor immunity, we next asked whether the mRNA-based delivery strategy offered an advantage over recombinant FLT3L protein. We therefore directly compared FLT3L mRNA/LNP with CDX-301, a recombinant human FLT3L protein used extensively in preclinical and clinical DC-expansion strategies (Bhardwaj et al., 2020; Hammerich et al., 2019), using the established intratumoral treatment regimen (Fig. 1C), with 2.5µg of FLT3L mRNA/LNP as before and 30µg CDX-301 per dose.

Tumors collected after FLT3L mRNA/LNP treatment were significantly smaller than those from CDX-301-treated mice (Fig. 4A). Individual tumor growth spider plots are shown in Supplementary Fig. 4C-E. We next compared the immune effects of the two FLT3L delivery approaches. Within the tumor, both treatments increased cDC1 abundance relative to vehicle, and the number of intratumoral cDC1s did not differ significantly between FLT3L mRNA/LNP and CDX-301 treatment (Fig. 4B). In contrast, CDX-301 produced a substantially greater increase in cDC1 frequency within the tumor-draining lymph node (tdLN) than FLT3L mRNA/LNP (Fig. 4B). cDC2 abundance did not significantly differ between the two FLT3L treatments in either the tumor or tdLN (Fig. 4C). No significant differences were detected between FLT3L mRNA/LNP and CDX-301 in intratumoral pDC, NK-cell, CD8⁺ T cell, or CD4⁺ T cell abundance at this time point (Fig. 4D-G). Nonetheless, the broader pattern of infiltration was not identical: pDC abundance was numerically higher following CDX-301, whereas NK- and CD8⁺ T cell abundance was numerically higher following FLT3L mRNA/LNP. Thus, comparable intratumoral cDC1 expansion occurred in distinct broader immune contexts following mRNA- and protein-based FLT3L delivery.

The greater peripheral cDC1 expansion produced by CDX-301 despite its weaker therapeutic efficacy suggested that systemic DC expansion alone was insufficient to explain tumor control. We therefore compared the capacity of recombinant FLT3L and FLT3L mRNA/LNP to expand conventional DC populations following administration by different peripheral routes in non-tumor-bearing mice. Mice received either FLT3L mRNA/LNP or CDX-301 on days 0, 4, and 8, followed by analysis of the spleen and lymph nodes on day 10 (Fig. 4H). Across subcutaneous, intramuscular, and intraperitoneal administration routes, CDX-301 induced pronounced expansion of cDC populations in peripheral lymphoid tissues, with particularly strong increases in lymph-node cDC1s and in cDC2s in both spleen and lymph nodes (Fig. 4I,J). In comparison, FLT3L mRNA/LNP produced substantially less peripheral DC expansion when administered through these routes.

Together, these findings show that the greater antitumor activity of FLT3L mRNA/LNP over protein-based delivery is not explained by greater systemic expansion of conventional DCs. Rather, they support the importance of the delivery context. The numerical enrichment of NK and CD8⁺ T cells with FLT3L mRNA/LNP (Fig. 4E,F) further raises the possibility that local mRNA delivery generates a more effector-enriched intratumoral immune context than recombinant protein.

### mRNA vaccine formulation, nucleoside modification, and administration route shape antigen-specific immunity and therapeutic efficacy

Given the monotherapy activity of intratumoral FLT3L mRNA/LNP, we next sought to determine whether local DC expansion could augment mRNA cancer vaccination. However, clinically and experimentally advanced mRNA vaccines differ substantially in formulation, RNA modification, and route of administration. Using a B16 tumor-directed mRNA vaccine construct, we compared clinically relevant combinations of formulation, RNA modification, and administration route to identify a vaccination strategy suitable for combination in our model.

We generated mRNA/LPX and mRNA/LNP formulations and first characterized their physicochemical properties. mRNA complexation altered both particle size and surface charge, with mRNA-LPX displaying a larger hydrodynamic diameter and strongly negative zeta potential, whereas mRNA-LNP particles were smaller and exhibited a near-neutral surface charge (Fig. 5A,B). Following intravenous administration of luciferase mRNA-LPX, luciferase expression was readily detectable in the splenic region by in vivo imaging six hours after injection, confirming functional systemic delivery and a distribution consistent with the APC-targeting behavior previously described for intravenous RNA-LPX (Kranz et al., 2016) (Fig. 5C). mRNA size and integrity, dsRNA content via J2 dotblot, and encapsulation efficiency measurements are provided in Supplementary Fig. 5.

**Figure 5.**
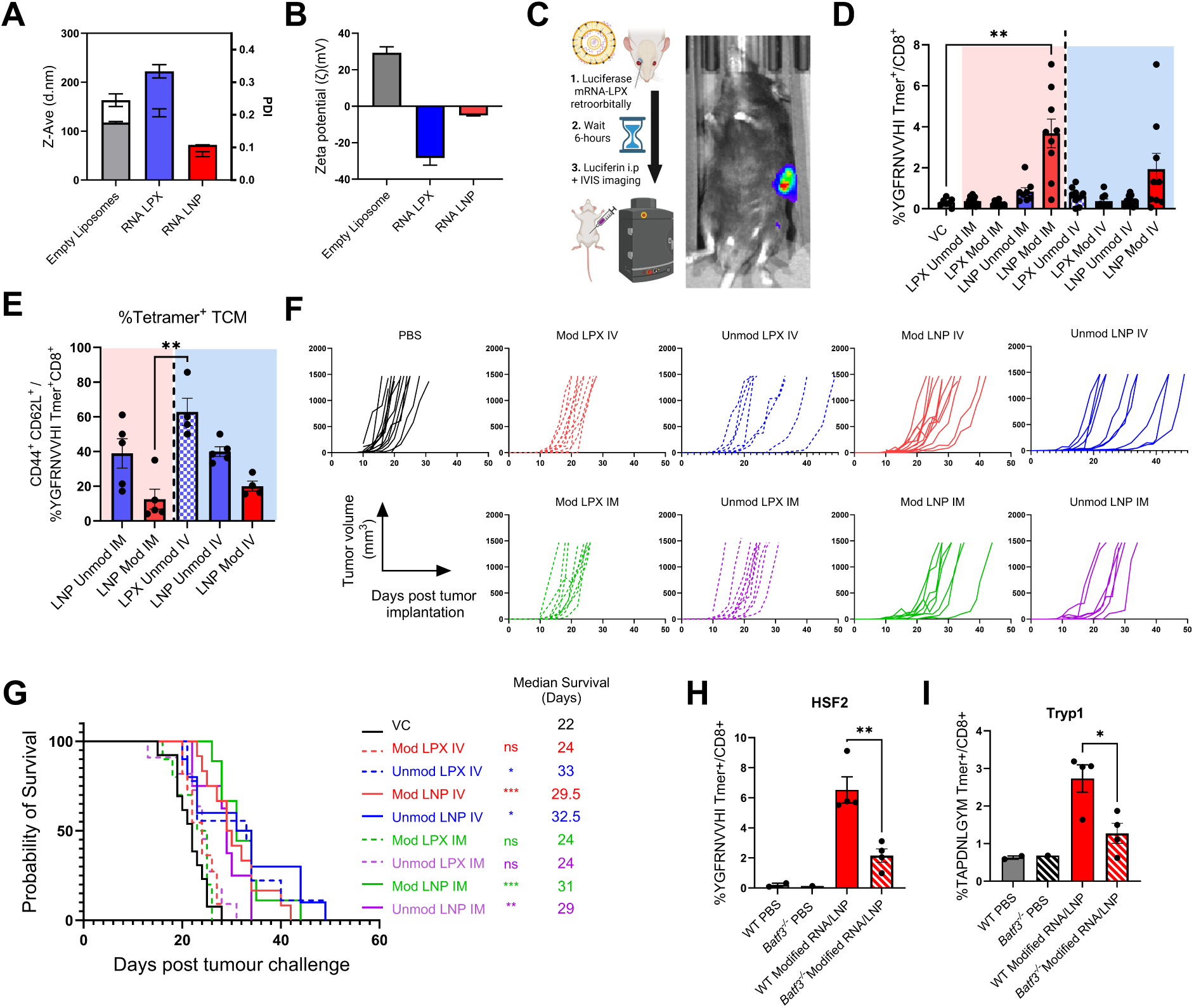
mRNA vaccine formulation, RNA modification, and route of administration shape antigen-specific immunity and therapeutic efficacy. (A,B) Physicochemical characterization of empty liposomes, RNA-LPX, and RNA-LNP formulations. (A) Z-average particle diameter and polydispersity index (PDI). (B) Zeta potential. (C) Assessment of functional RNA-LPX delivery in vivo. Mice received luciferase-encoding mRNA-LPX by retro-orbital administration and were imaged by IVIS six hours later following intraperitoneal administration of luciferin; representative bioluminescence image is shown. (D) Frequency of YGFRNVVHI/HSF2 tetramer-positive cells among CD8⁺ T cells following vaccination with modified (Mod) or unmodified (Unmod) mRNA formulated as LPX or LNP and administered intramuscularly (IM) or intravenously (IV). Vehicle control (VC) mice are shown for comparison. (E) Frequency of CD44⁺CD62L⁺ central-memory-like cells among tetramer-positive CD8⁺ T cells following the indicated vaccination strategies. (F) Individual tumor-growth curves following vaccination with modified or unmodified mRNA formulated as LPX or LNP and administered IV or IM. PBS/vehicle-treated mice are shown as controls. (G) Survival of tumor-bearing mice receiving the indicated vaccination regimens. Median survival for each treatment group is shown. (H,I) Contribution of cDC1s to vaccine-induced tumor-antigen-specific CD8⁺ T cell responses. Wild-type or *Batf3*^−/−^ mice received PBS or modified mRNA/LNP vaccination, followed by quantification of (H) HSF2-specific and (I) TYRP1-specific CD8⁺ T cells by tetramer staining. Statistical analyses: (D-E) The abundance of immune cells between treatment groups was compared using Kruskal Wallis test followed by Dunn’s multiple comparison. (G) Kaplan–Meier survival curves were compared using the log-rank (Mantel–Cox) test, with pairwise comparisons between vehicle control (VC) and treatment groups. (H-I) The abundance of antigen specific cells was compared using an unpaired t test between groups. Data are presented as individual mice with mean ± SEM where applicable. Statistical significance is indicated in the figure; ns, not significant.

We then compared vaccination using LPX or LNP formulations containing either N1-methylpseudouridine (m1Ψ)-modified or unmodified mRNA and administered by intramuscular (IM) or intravenous (IV) routes. Vaccination induced HSF2-specific CD8⁺ T cell responses in the spleen to different extents depending on formulation, RNA modification, and route (Fig. 5D). Among the IM regimens, modified mRNA formulated in LNPs generated the highest frequency of HSF2-specific CD8⁺ T cells. Modified LNP vaccination also remained effective following IV delivery, whereas CD8^+^ responses to unmodified LNP were lower by either route. LPX vaccination was poorly immunogenic following IM administration, with the clearest LPX response only observed after IV delivery of unmodified mRNA. Thus, antigen-specific CD8⁺ T cell responses differed markedly across combinations of formulation, RNA modification, and administration route.

The phenotype of vaccine-induced cells was similarly dependent on vaccination strategy. Analysis of the tetramer-positive compartment revealed differences in the proportion of CD44⁺CD62L⁺ central-memory-like cells, with unmodified mRNA delivered via LNP or LPX producing a higher proportion of tetramer-positive central-memory-like cells than modified LNP vaccination (Fig. 5E). Thus, mRNA-vaccine design influenced not only the magnitude of the antigen-specific response but also the phenotype of the responding T cell population.

We next determined whether these immunological differences translated into therapeutic activity in tumor-bearing mice. Vehicle-treated animals showed rapid tumor progression, with a median survival of 22 days (Fig. 5F,G). Therapeutic efficacy varied substantially between vaccination strategies. Modified LPX vaccination did not significantly improve survival following either IV or IM administration, whereas IV unmodified LPX vaccination prolonged median survival to 33 days. In contrast, both modified and unmodified LNP vaccines provided therapeutic benefit. IV modified and unmodified LNP vaccination extended median survival to 29.5 and 32.5 days, respectively, while IM modified and unmodified LNP vaccination extended median survival to 31 and 29 days, respectively (Fig. 5F,G). Notably, therapeutic efficacy did not directly correlate with the magnitude of the tetramer-positive responses: several LNP regimens produced broadly similar survival benefits despite substantial differences in HSF2-specific CD8⁺ T cell frequency. The higher proportion of central-memory-like cells generated by some lower-magnitude regimens raises the possibility that response phenotype, in addition to magnitude, may contribute to tumor control. Together, these experiments show that formulation, RNA modification, and route influence vaccine immunogenicity, phenotype, and therapeutic activity. Modified mRNA/LNP administered intramuscularly generated strong antigen-specific responses and therapeutic benefit, providing the vaccination strategy used in subsequent combination experiments.

Given the central role of cDC1s in tumor-antigen presentation, we next asked whether these cells were required for generation of vaccine-induced tumor-reactive CD8⁺ T cell responses. Vaccination with modified mRNA/LNP generated robust HSF2-specific CD8⁺ T cell responses in wild-type mice, whereas these responses were significantly reduced in *Batf3^−/−^* mice (Fig. 5H). A similar reduction was observed for TYRP1-specific CD8⁺ T cells (Fig. 5I). Antigen-specific cells nevertheless remained detectable in the absence of cDC1s, indicating that cDC1s are not absolutely required for induction of tumor-reactive CD8⁺ T cells following mRNA/LNP vaccination under these conditions, but contribute to achieving the full magnitude of the response.

Collectively, these findings indicate that the magnitude of vaccine-induced antigen-specific CD8⁺ T cell responses alone does not adequately account for the therapeutic activity observed across mRNA vaccination strategies. Although optimization of antigen-specific immunity remains important, these observations suggest that additional factors may limit the conversion of vaccine immunogenicity into effective tumor control. We therefore asked whether remodeling the intratumoral DC compartment could enhance the therapeutic efficacy of an immunogenic mRNA vaccination regimen.

### Intratumoral FLT3L mRNA/LNP enhances the therapeutic efficacy of mRNA vaccination

Having established that cDC1s contribute to both FLT3L-mediated tumor control and the magnitude of mRNA vaccine-induced antigen-specific immunity, we asked whether local expansion of the DC compartment could improve therapeutic vaccination. B16F10-challenged mice therefore received intratumoral FLT3L mRNA/LNP on days 5, 9, and 13 after tumor challenge, together with intramuscular mRNA vaccination on days 7 and 14 (Fig. 6A).

**Figure 6.**
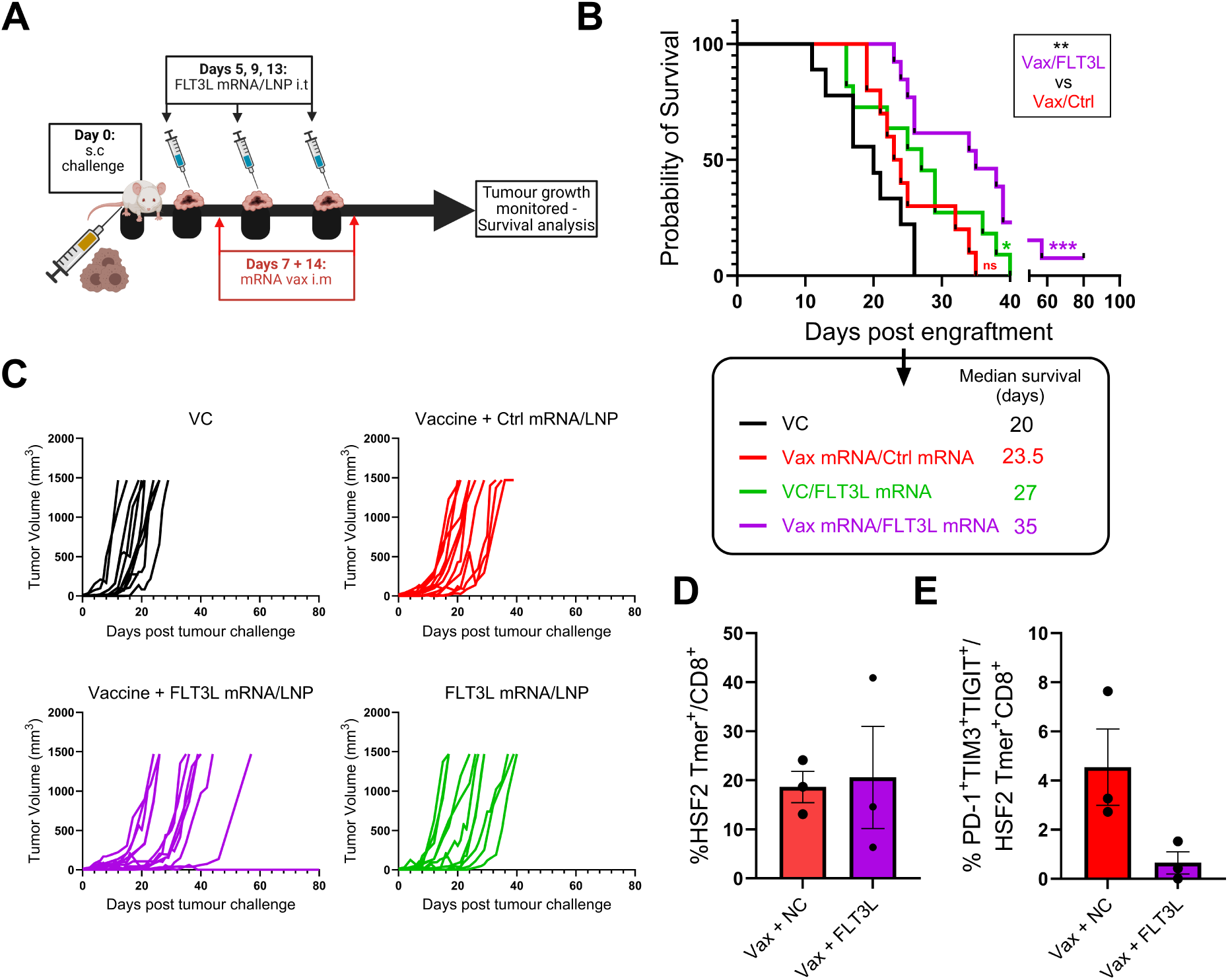
Intratumoral FLT3L mRNA/LNP enhances therapeutic responses to mRNA vaccination. (A) Experimental schematic. Mice were challenged subcutaneously with tumor cells on day 0 and received intratumoral FLT3L mRNA/LNP or corresponding control treatment on days 5, 9, and 13 and intramuscular mRNA vaccination or control treatment on days 7 and 14. Tumor growth and survival were monitored longitudinally. (B) Survival of mice receiving vehicle control (VC), mRNA vaccine with control mRNA/LNP, FLT3L mRNA/LNP alone, or combined mRNA vaccination and FLT3L mRNA/LNP. Median survival for each group is indicated. (C) Individual tumor-growth curves for the treatment groups shown in (B). (D) Frequency of HSF2 tetramer-positive cells among CD8⁺ T cells in vaccinated mice receiving intratumoral control mRNA/LNP or FLT3L mRNA/LNP. (E) Frequency of PD-1⁺TIM-3⁺TIGIT⁺ cells among HSF2 tetramer-positive CD8⁺ T cells following the indicated treatments. Statistical analyses: (B) Kaplan–Meier survival curves were compared using the log-rank (Mantel–Cox) test, with pairwise comparisons between groups. Data are presented as individual mice with mean ± SEM where applicable. Statistical significance is indicated in the figure.

Although i.m tumor directed mRNA vaccination generated robust antigen-specific CD8⁺ T cell responses, vaccination alone provided limited therapeutic benefit against established B16F10 tumors. We therefore investigated whether local FLT3L mRNA/LNP delivery could augment the therapeutic activity of vaccination by remodeling the intratumoral immune compartment (Fig. 6A). Median survival was 20 days in vehicle-treated mice, 23.5 days in vaccinated mice, and 27 days in mice receiving FLT3L mRNA/LNP alone. In contrast, combining intratumoral FLT3L mRNA/LNP delivery with mRNA vaccination significantly prolonged survival compared with vaccination alone, increasing median survival to 35 days (Fig. 6B). Individual tumor-growth trajectories further illustrated the therapeutic benefit of the combined intervention (Fig. 6C).

We next asked whether the improved therapeutic response was associated with an increase in the magnitude of the vaccine-induced antigen-specific CD8⁺ T cell response. The frequency of HSF2 tetramer-positive CD8⁺ T cells in the TME was similar between mice receiving vaccine with control mRNA/LNP and those receiving vaccine together with FLT3L mRNA/LNP (Fig. 6D). Among HSF2 tetramer-positive CD8⁺ T cells, the proportion simultaneously expressing PD-1, TIM-3, and TIGIT was numerically lower in mice receiving vaccine plus FLT3L mRNA/LNP than in mice receiving vaccine with control mRNA/LNP (Fig. 6E). These data raise the possibility that FLT3L alters the state or intratumoral fate of vaccine-induced T cells rather than simply increasing their abundance. Thus, the enhanced tumor control produced by the combination was not accompanied by an obvious increase in the overall frequency of HSF2-specific CD8⁺ T cells at the time point examined.

Together, the combination studies support a therapeutic strategy in which antigen-directed vaccination is coordinated with local remodeling of the tumor DC compartment to improve antitumor efficacy and potentially limit T cell exhaustion.

## Discussion

Therapeutic cancer vaccines can generate tumor-reactive T cell responses, yet their efficacy ultimately depends on whether these responses can function and be supported within tumors. Clinical studies of individualized mRNA vaccines have demonstrated durable neoantigen-specific responses and encouraging clinical activity (Rojas et al., 2023; Weber et al., 2024). Our findings identify intratumoral FLT3L mRNA/LNP as a means of increasing tumor DC availability and improving vaccination-associated tumor control. FLT3L mRNA/LNP treatment remodeled the intratumoral DC compartment, enhanced endogenous tumor antigen-specific T cell responses, promoted cDC1-dependent antitumor activity, and significantly enhanced the efficacy of mRNA vaccination. Thus, optimizing vaccine priming alone may be insufficient, as the cellular infrastructure supporting vaccine-induced T cells within the TME may itself be therapeutically limiting.

This concept is consistent with an increasingly broad role for cDC1s beyond initial cross-priming. Tumor cDC1s are effective at presenting tumor antigen to CD8 T cells, promote effector T cell recruitment through CXCL9/10 (Böttcher et al., 2018; Spranger et al., 2017), and are important determinants of responsiveness to several forms of cancer immunotherapy(Ward et al., 2026). Accordingly, expanding the DC compartment with FLT3L has long been therapeutically attractive. Recombinant FLT3L can increase DC abundance and improve immunotherapy in preclinical models (Salmon et al., 2016), while FLT3L combined with local tumor irradiation and DC activation formed the basis of an *in situ* vaccination strategy capable of generating systemic antitumor responses in patients with lymphoma (Hammerich et al., 2019). Recombinant FLT3L has also previously enhanced the efficacy of RNA vaccination when administered systemically before intranodal RNA immunization (Kreiter et al., 2011). More recently, intratumoral delivery of FLT3L-encoding mRNA alongside additional immunostimulatory mRNAs and delivery platforms has demonstrated therapeutic activity in preclinical tumor models (Gazzillo et al., 2026; Hou et al., 2025). Our findings extend these observations by demonstrating the therapeutic activity of intratumoral FLT3L mRNA/LNP as a single agent across multiple tumor models and its capacity to augment a separately administered, antigen-directed mRNA cancer vaccine.

An important observation from our study is that the magnitude of peripheral DC expansion did not necessarily reflect therapeutic activity. Recombinant FLT3L produced greater peripheral DC expansion without matching the antitumor activity of FLT3L mRNA/LNP under the same intratumoral administration schedule. At the tumor site, the two modalities generated comparable cDC1 densities but distinct broader immune patterns: CDX-301 was associated with numerically greater pDC density, whereas FLT3L mRNA/LNP showed numerical enrichment of NK and CD8⁺ T cells. Although these individual differences were not statistically significant, they raise the possibility that mRNA delivery generates a qualitatively different intratumoral immune context from recombinant protein. Differences in protein format, dose, exposure kinetics, and formulation-associated inflammation could each contribute to these observations. Indeed, previous work demonstrating enhanced therapeutic activity through albumin-fused FLT3L illustrates the importance of modulating FLT3L biodistribution and exposure (Lam et al., 2024). Collectively, these findings suggest that the therapeutic potential of FLT3L-based interventions cannot be inferred from the magnitude of peripheral DC expansion alone and highlight the importance of the context in which DC expansion occurs.

Spatial organization may be an important component of this effect. Related work has identified stimulatory cDC1–CD8 niches in mouse tumors and associated cDC1–CD8 spatial organization with checkpoint responses in human melanoma (Gobbini et al., 2025; Meiser et al., 2023; Piot et al., 2025). Recent evidence that systemic recombinant FLT3L-Ig administration expands perivascular CCR7⁺ DC niches further supports the capacity of FLT3 agonism to remodel the spatial organization of the intratumoral immune compartment (Tarlatt et al., 2026). Here we demonstrated that in the profiled FLT3L-treated B16 tumor, cDC1s preferentially associated with CD8 T cells, and these neighborhoods were enriched for IFN-responsive immune states and IFN-associated transcriptional programs in neighboring tumor cells. Together with earlier evidence that cDC1s recruit effector cells into tumors, these observations support a model in which cDC1 abundance may influence the probability that tumor-reactive T cells enter and participate in favorable multicellular immune niches. The increased detection of *Cd274* (PD-L1) transcripts in CD8-proximal cDC1s is also consistent with the IFN-responsive nature of these sites and provides a potential biological rationale for combining FLT3L-mediated DC remodeling with checkpoint blockade. Although our spatial analyses do not establish whether IFN signaling drives niche formation or emerges from interactions within these niches, they highlight the potential functional relevance of DC–T cell organization in addition to DC abundance.

Our vaccine experiments also help reconcile apparently divergent observations regarding the requirement for cDC1s during mRNA vaccination. Early work with BNT162b2 found reduced CD8 T cell responses in Batf3-deficient mice, suggesting an important contribution from cross-presenting DCs (Li et al., 2022). Recent studies have substantially refined this model. (Jo et al., 2026) demonstrated that mRNA-LNP vaccines can engage cDC1s and cDC2s redundantly and generate CD8 T cell responses independently of WDFY4-dependent cross-presentation, in part through acquisition of peptide-MHC-I complexes by DCs. (Muro et al., 2026) independently found that intramuscular mRNA-LNP was preferentially taken up by migratory cDC2s and supported prolonged MHC-I antigen presentation without requiring canonical cross-presentation. Our findings are compatible with this revised framework: tumor-antigen-specific CD8 T cells were still generated in the absence of cDC1s, but their magnitude was reduced. We therefore interpret our data as supporting a contribution of cDC1s to achieving the full magnitude of mRNA/LNP-induced tumor-reactive CD8 T cell responses, without implying an absolute requirement for vaccine priming.

Importantly, our comparison of clinically relevant mRNA vaccination strategies revealed that differences in antigen-specific CD8⁺ T cell response magnitude did not consistently translate into corresponding differences in therapeutic efficacy. Although intramuscular nucleoside-modified mRNA/LNP vaccination generated the largest splenic HSF2-specific CD8⁺ T cell response, other vaccination regimens generating lower antigen-specific responses achieved comparable therapeutic outcomes. Differences in the phenotype of vaccine-induced T cells further suggest that vaccination strategy can influence both the magnitude and composition of the antigen-specific response. These observations highlight the limitations of assessing therapeutic cancer vaccine candidates on the basis of immunogenicity alone and reinforce the importance of evaluating vaccine design in the context of established disease. Our combination experiments extend this concept by demonstrating that the therapeutic activity of an immunogenic mRNA vaccine can be improved through an additional intervention directed at the TME.

The mechanisms underlying this enhanced therapeutic activity warrant further investigation. The therapeutic benefit observed following the addition of intratumoral FLT3L mRNA/LNP to vaccination was not accompanied by an apparent increase in intratumoral HSF2-specific CD8⁺ T cell frequency at the time point examined. The numerical reduction in PD-1⁺TIM-3⁺TIGIT⁺ antigen-specific cells raises the possibility that FLT3L-mediated immune remodeling influences the functional state or differentiation of tumor-reactive T cells. Recent work demonstrating that FLT3L-mediated cDC1 expansion promotes stem-like CD8⁺ T cell responses through DC trafficking to tumor-draining lymph nodes further highlights the capacity of DC-directed interventions to influence T cell differentiation (Lai et al., 2026). Thus, both intratumoral DC–T cell interactions and DC-mediated regulation of immunity within tdLNs represent plausible contributors to the therapeutic benefit observed here. Importantly, intratumoral FLT3L mRNA/LNP monotherapy enhanced endogenous tumor antigen-specific CD8⁺ T cell responses in the absence of exogenous antigen administration. This activity was accompanied by increased intratumoral cDC1 density, without significant changes in cDC frequencies within the tdLN at the time point examined. Although this does not exclude a contribution from DC migration or antigen presentation within the tdLN, these findings highlight the potential of local DC remodeling to mobilize endogenous antitumor immunity. Such responses may complement vaccine-induced immunity and contribute to the enhanced therapeutic efficacy of the combined intervention.

An additional potential advantage of increasing intratumoral cDC1 availability is the capacity to broaden antitumor immunity beyond the antigens encoded by a therapeutic vaccine. Through acquisition and cross-presentation of endogenous tumor antigens, cDC1s may facilitate the recruitment of T cell responses against previously untargeted tumor epitopes, potentially promoting epitope spreading following vaccine-induced tumor cell killing. This may be particularly relevant to personalized cancer vaccination, where antigen selection remains constrained by intratumoral heterogeneity, HLA diversity, and limitations in predicting naturally processed and immunogenic epitopes. Indeed, previous studies have demonstrated that FLT3L-based DC-targeted therapy, combined with CD40 agonism, can broaden CD8⁺ T cell responses against endogenous tumor neoantigens (López et al., 2024). In our study, the increased frequencies of HSF2- and TYRP1-reactive CD8⁺ T cells following FLT3L mRNA/LNP monotherapy demonstrate the capacity of this approach to augment endogenous tumor antigen-specific T cell responses. Although these findings do not directly establish increased cross-presentation or epitope spreading, they provide a rationale for investigating whether FLT3L-mediated DC remodelling can broaden antitumor immunity beyond the antigens encoded by a therapeutic vaccine.

These findings also provide a foundation for further mechanistic investigation. Although spatial profiling was performed on one tumor per condition, the analyses identified non-random cellular organization within individual tumors and revealed associated immune states that warrant further validation. The targeted MERFISH panel provided insight into these spatial relationships, while broader transcriptomic and functional analyses could further resolve the signaling pathways and cellular interactions underlying these immune neighborhoods. Combining FLT3L mRNA/LNP with therapeutic vaccination improved tumor control, and future longitudinal studies will help determine the relative contributions of T cell recruitment, persistence, and functional differentiation to this enhanced efficacy. Together, these approaches may further define how local DC remodeling supports productive antitumor immunity.

Overall, our results support a model in which DC availability and organization represent therapeutically modifiable determinants of cancer-vaccine efficacy. Recent studies demonstrate considerable flexibility in how mRNA vaccines engage DC subsets during priming; our findings suggest that this redundancy does not preclude a quantitative contribution from cDC1s or the therapeutic value of expanding them within tumors. Increased cDC1 availability within tumors was associated with spatial organization with cytotoxic lymphocytes and improved efficacy of an administered mRNA vaccine. Coordinating antigen-directed mRNA vaccination with therapeutic modulation of the immune environment in which tumor-reactive T cells operate therefore represents a promising strategy for improving cancer vaccine efficacy against established disease.

## Methods

### Mice and ethical approval

All animal studies were conducted in accordance with institutional guidelines under an approved Icahn School of Medicine at Mount Sinai IACUC protocol (IACUC 2016-0028). Experiments were performed using male and female mice 8–12 weeks of age. Wild-type C57BL/6 and BALB/c mice were bred in-house or obtained from Charles River Laboratories. *Batf3^-/-^* mice were maintained and bred in-house on a C57BL/6 background.

### mRNA synthesis

mRNAs were generated by *in vitro* transcription as previously described (Ward et al., 2025). Briefly, plasmid DNA templates were linearized downstream of the encoded poly(A) sequence and used for T7 RNA polymerase-mediated *in vitro* transcription with co-transcriptional 5′ capping using CleanCap AG. For modified mRNA, uridine was replaced with N1-methylpseudouridine (m1Ψ), whereas unmodified mRNA was generated using uridine. Following transcription, template DNA was removed by DNase treatment, and mRNA was purified using an RNA cleanup column. Unmodified mRNA used in the platform-comparison experiments underwent an additional enzymatic purification step using the CELLscript RNase III kit to reduce double-stranded RNA contaminants. RNA concentration and integrity were assessed before formulation. FLT3L, Control and Luciferase encoding mRNA all utilized modified mRNA.

### mRNA/LNP formulation

mRNA/LNPs were formulated using a NanoAssemblr Benchtop microfluidic system. mRNA was diluted to approximately 0.2 mg/mL in 100 mM sodium acetate buffer (pH 4.5). The lipid phase comprised SM-102, DSPC, cholesterol, and DMG-PEG2000 at a molar ratio of 50:10:38.5:1.5, prepared at a total lipid concentration of 25 mM in absolute ethanol. Formulations were prepared at an approximate N/P ratio of 6 using an aqueous:organic flow-rate ratio of 3:1 and a total flow rate of 12 mL/min. The resulting LNP suspension was immediately diluted approximately 1:40 in ice-cold PBS (pH 7.4) and buffer exchanged and concentrated using 100-kDa MWCO centrifugal filters at 2,000 × *g* and 4°C. For long-term storage, formulations were supplemented with 10% (w/v) sucrose and stored at −80°C.

### Liposome and mRNA/LPX formulation

Cationic liposomes used for mRNA/LPX generation were prepared from DOTMA and DOPE at a 1:1 weight ratio. Lipids were dissolved in ethanol, combined with aqueous buffer at an aqueous:organic ratio of 3:1, rapidly mixed by pipetting, briefly vortexed, and subsequently buffer exchanged against 10 mM Tris. Liposomes were concentrated to approximately 6 mg/mL before complex formation. For mRNA/LPX preparation, liposomes were combined with mRNA at a positive-to-negative charge ratio of 1.3:2, calculated from cationic DOTMA head groups and RNA phosphodiester groups. RNase-free water, NaCl, mRNA, and liposome dispersion were combined sequentially, with NaCl adjusted to a final concentration of 150 mM. Complexes were mixed by pipetting, briefly vortexed, and incubated for at least 30 min before use. LPX formulations were prepared with minimal Tris buffer carryover and used within 6 h of preparation.

### Cell culture conditions

B16F10 and MC38 cells were cultured in Dulbecco’s modified Eagle medium (DMEM) supplemented with 10% fetal bovine serum (FBS), 1% penicillin–streptomycin, and 1% L-glutamine. CT26 cells were cultured in RPMI 1640 GlutaMAX supplemented with 10% FBS and 1% penicillin–streptomycin.

### Subcutaneous tumor models

C57BL/6 mice were implanted subcutaneously in the right flank with B16F10 melanoma (3.5 × 10⁵ cells) or MC38 (3.5 × 10⁵ cells), and BALB/c mice were implanted with CT26 cells (2 × 10⁵ cells). Intratumoral treatment was initiated when tumors reached approximately 3 mm in diameter, except in the experiment evaluating treatment initiation at tumor diameters of 4, 6, or 8 mm. Upon reaching the designated treatment size, mice were randomized to experimental groups. Bilateral B16F10 tumors were used to assess effects on injected and contralateral lesions. Tumor dimensions were measured longitudinally using calipers, and tumor volume was calculated as length × width²/2. Separate cohorts were collected for immune profiling. At designated time points or upon reaching the humane endpoint (tumor diameter ≥15 mm), mice were euthanized by CO₂ inhalation followed by cervical dislocation. Tumors, spleens, tumor-draining lymph nodes, and blood were collected immediately following euthanasia. Tumors were dissociated using the Miltenyi Biotec Mouse Tumor Dissociation Kit and gentleMACS Dissociator with the m_TDK_1 program, and cell suspensions were passed through a 70-µm filter.

### mRNA vaccination and combination therapy

The B16F10 tumor-directed mRNA vaccine design was identical to that described previously (Karekar et al., 2024; Ward et al., 2025). Vaccines were administered at 5 µg of mRNA per dose. For vaccination platform comparisons, modified or unmodified mRNA was formulated as LNPs or LPX and administered intramuscularly (IM) or intravenously (IV), as indicated in the corresponding figures. For combination vaccination studies, mice received intratumoral FLT3L mRNA/LNP or control treatment on days 5, 9, and 13 following tumor challenge, with intramuscular mRNA vaccination on days 7 and 14. For immune profiling following FLT3L monotherapy, tissues were collected on day 10 following initial treatment. For combination vaccination studies, tumors were collected on day 20 following tumor challenge. For immune checkpoint blockade studies, anti-PD-1 antibody (clone RMP1-14) or the corresponding isotype control antibody was administered intraperitoneally at 200 µg per dose, beginning on day 10 following tumor challenge, then every 4 days.

### Flow cytometry

Multiparameter flow cytometry was performed using a Cytek Aurora spectral flow cytometer to characterize tumor-infiltrating and lymphoid immune populations. Cells were first stained with a viability dye (1:1,000) for 20 min at room temperature, washed, and incubated with the surface-antibody cocktail for 1 h at room temperature. Antibodies were generally used at a 1:200 dilution, with CADM1-biotin and streptavidin-Texas Red used at 1:500. Following surface staining, cells were washed and, where required, incubated with the secondary staining reagent for 30 min at room temperature. Cells were subsequently washed, fixed in 2% paraformaldehyde for 20 min on ice, washed again, and resuspended in staining buffer before acquisition.

Antigen-specific CD8⁺ T cell responses were quantified using HSF2- and TYRP1-specific peptide–MHC tetramers. Cells were resuspended in staining buffer consisting of PBS supplemented with 2% FBS and pretreated with 50nM dasatinib for 30 mins at room temperature. Without washing, peptide–MHC tetramers were added and cells were incubated on ice for 30 min. Cells were subsequently washed and stained with viability dye and surface-antibody cocktail. Surface staining was performed for 30 min on ice. Antibodies were generally used at a final dilution of 1:200, with anti-CD8 used at 1:400. Cells were washed, resuspended in staining buffer, and analyzed by flow cytometry without fixation.

### Serum collection and analysis

Blood was collected from mice and allowed to coagulate overnight at 4°C. Samples were centrifuged at 11,000 × g for 11 min at 4°C, and the serum supernatant was collected for downstream analysis.

Serum FLT3L concentrations were measured using an R&D Systems DuoSet ELISA according to the manufacturer’s instructions. Serum biochemical analysis of renal and hepatic function was performed by the Pathology Core at the Icahn School of Medicine at Mount Sinai. Analytes included alanine aminotransferase (ALT), aspartate aminotransferase (AST), blood urea nitrogen (BUN), creatinine, alkaline phosphatase (ALP), and γ-glutamyl transferase (GGT).

### MERFISH acquisition, cell assignment and spatial analysis

#### Sample preparation and imaging

Selected regions from one B16F10 tumor per treatment condition (vehicle control [VC], control mRNA/LNP [NC], and FLT3L mRNA/LNP [FL]) were profiled using MERFISH 2.0 chemistry on the Vizgen MERSCOPE platform. Tumors were formalin-fixed and paraffin-embedded (FFPE) and sectioned at a thickness of 10 µm. Sections were prepared according to Vizgen’s *MERFISH 2.0 Sample Preparation User Guide for Sectioned Tissue Samples* (document 91600132, Rev B).

#### Gene panel design

The custom mouse panel was adapted from a 500-gene panel designed through the Vizgen Portal. The original panel included five to ten canonical markers per cell type and ligand–receptor pairs from cytokine and chemokine signaling pathways. The panel was further customized for this study to incorporate additional targets relevant to tumor immunology. The complete 501-gene panel is provided in Supplementary Table 1.

#### Cell segmentation

Initial cell boundaries were generated from DAPI and Cellbound3 (a proprietary antibody cocktail manufactured by Vizgen) images using Cellpose in the Vizgen Post processing Tool (VPT v1.3). The resulting masks were used as a segmentation prior for Baysor (v0.6.2). Baysor was run in two dimensions using global transcript coordinates, a scale parameter of −1, and a prior segmentation confidence of 0.99. The resulting cell boundaries and cell-by-gene count matrices were supplied to VPT v1.3 to update the original VZG files. These files were compatible with the MERSCOPE Visualizer software, enabling visualization of Baysor-derived cell boundaries alongside the original MERSCOPE imaging and staining data. Cell-by-gene counts and cell-centroid coordinates were used for downstream analyses, and cells with fewer than 10 detected transcripts were excluded.

#### Cell-type annotation

Cell identities were assigned using predefined marker-based rules. cDC1s were defined by detection of at least two of *Xcr1, Clec9a, Itgae, Flt3, Batf3, Irf8*, and *Itgax*. B cells were identified by detection of *Cd19* or *Ms4a1*, T cell lineage marker positivity by detection of *Cd3d, Cd3e*, or *Cd3g*, NK-marker positivity by detection of *Ncr1, Klrk1*, or *Klrc1*, macrophage-like cells by detection of *Adgre1*, and monocyte-like cells by detection of *Cd14* or *Csf1r*. cDC2s were defined as *Sirpa⁺Itgax⁺* cells lacking the cDC1 signature and excluding B-lineage, T lineage, NK-marker-positive, macrophage-like, and *Cd14*⁺ cells.

CD8⁺ T cells were defined by *Cd8a* detection after exclusion of B cells, NK-marker-positive cells, macrophage-like cells, monocyte-like cells, cDC1s, and cDC2s. Final NK-cell calls required NK-marker detection with exclusion of T lineage-marker-positive cells, B cells, macrophage-like cells, monocyte-like cells, cDC1s, and cDC2s. Regulatory T cells (Tregs) were defined by *Foxp3* detection after exclusion of B cells, final NK-cell calls, macrophage-like cells, monocyte-like cells, cDC1s, cDC2s, and CD8⁺ T cells. Conventional CD4⁺ T cells were defined by *Cd4* detection using the same exclusion criteria, with additional exclusion of Tregs.

For the tumor-cell neighborhood analysis, B16 melanoma cells were identified by detection of at least two of three melanoma-lineage markers (*Mlana*, *Mitf*, and *Sox10*). To minimize potential misclassification arising from transcript colocalization or segmentation ambiguity, cells previously classified as cDC1s, cDC2s, CD8⁺ T cells, NK cells, B cells, T cell lineage-marker-positive cells, macrophage-like cells, or monocyte-like cells were excluded.

#### Spatial and transcriptional analyses

Spatial relationships were calculated from cell-centroid coordinates in µm using Euclidean distances and SciPy cKDTree queries. Unless otherwise indicated, a neighborhood was defined by the presence of at least one target cell within 50 µm of a source cell. For cDC-lineage preference analyses, cDC1 and cDC2 identities were randomly reassigned among fixed conventional DC positions, preserving the observed counts and target cell positions. Differences in neighborhood frequencies between cDC1s and cDC2s were evaluated using 10,000 permutations and two-sided empirical *P* values calculated relative to the permutation-distribution mean, with a plus-one correction.

For the cDC1–CD8 enrichment analysis, the primary statistic was the fraction of cDC1s with at least one CD8⁺ T cell within 50 µm. Conventional DC and CD8⁺ T cell positions were held fixed, and cDC1 and cDC2 identities were randomly reassigned while preserving their observed numbers. Enrichment was calculated as the observed fraction divided by the mean of the resulting null distribution. One-sided empirical *P* values for enrichment were calculated using 10,000 permutations with a plus-one correction. To account for spatial variation with distance from the tumor margin, the FL tumor footprint was reconstructed from cell coordinates on a 20-µm grid, and each cell was assigned a distance from the reconstructed tumor boundary. Conventional DCs were stratified into 0–100, 100–200, 200–300, 300–400, 400–500, 500–600, and ≥600-µm depth intervals, and DC identities were permuted only among conventional DCs within the same depth stratum.

The core IFN-response gene set comprised *Irf1, Irf7, Stat1, Stat2*, and *Isg15*. For lineage-specific transcriptional analyses, individual gene values were z-standardized within each cell population and averaged to generate per-cell program scores. These scores were interpreted within lineages and were not compared directly between cell populations. Neighborhood-associated changes in IFN-response scores were calculated as the difference in mean scores between proximal and distal cell populations, with statistical significance assessed using two-sided permutation tests.

For individual-gene analyses, expression was reported as the percentage of cells with at least one detected transcript of the indicated gene. For the tumor-cell neighborhood analysis, melanoma cells were classified according to the presence of cDC1s and/or CD8⁺ T cells within 50 µm. Tumor-cell IFN-response burden was defined as the number of distinct genes detected from the five-gene IFN-response core (range, 0–5) and summarized as the mean number of detected genes per tumor cell within each neighborhood category.

Permutation tests used 10,000 randomizations with a plus-one correction and a fixed NumPy default_rng seed of 12345. Spatial and transcriptional permutation tests assessed associations within individual tumors and did not constitute statistical comparisons between biologically replicated treatment groups.

### CyCIF imaging and spatial analysis

CyCIF was performed on one MC38 tumor each from control mRNA/LNP (NC) and FLT3L mRNA/LNP (FL) treatment groups. Tissue sections were analyzed across sequential rounds of immunofluorescence staining and imaging using a CyteFinder HT II fluorescence scanner (RareCyte) for CD8, Prf1, PD-1, CD11c, CD11b, and CD68. Image tiles and successive imaging cycles were stitched and registered using ASHLAR, with Hoechst used as the registration reference, to generate registered multichannel OME-TIFF images. Registered images were imported into QuPath and single-cell segmentation was performed using InstanSeg. A Hoechst channel with suitable nuclear signal was used for segmentation, and per-cell whole-cell and cytoplasmic intensity measurements were exported for downstream analysis. Nuclear-ROI status was retained as a quality-control flag. Marker positivity was defined using fixed intensity thresholds applied consistently across samples. DC-like cells were defined as CD11c⁺CD68⁻CD8⁻ and the mutually exclusive CD8 compartment as CD8⁺CD11c⁻.

Spatial analyses were performed from cell-centroid coordinates. CD8⁺ T cells were classified as DC-proximal when located within 50 µm of a DC-like cell. For the primary DC–CD8 spatial-enrichment analysis, DC-like cell positions were held fixed, and the observed number of CD8 labels was randomly reassigned among eligible non-DC cell positions within the same tumor. The expected proximal CD8 fraction was estimated over 10,000 randomizations using a fixed random seed of 12345, and observed/expected enrichment was calculated as the observed proximal fraction divided by the mean null fraction. One-sided empirical P values were calculated using a plus-one correction.

### Statistical analysis

Flow-cytometry data were analyzed using FlowJo v10. Graphing and statistical analyses of in vivo and flow-cytometry experiments were performed using GraphPad Prism 11. Unless otherwise indicated, data are presented as individual biological replicates with mean ± SEM. Statistical tests were selected according to the experimental design and are specified in the corresponding figure legends. Survival curves were compared using the log-rank (Mantel–Cox) test. All statistical tests were two-sided unless otherwise indicated, and P < 0.05 was considered statistically significant.

MERFISH and CyCIF spatial analyses were performed in Python using NumPy, pandas, and SciPy, with spatial-neighbor analysis implemented using scipy.spatial.cKDTree. CyCIF image analysis additionally used ASHLAR for image stitching and registration and QuPath with InstanSeg for single-cell segmentation and intensity quantification. Permutation analyses used 10,000 randomizations with a fixed NumPy random seed of 12345 and empirical P values calculated using a plus-one correction. ChatGPT (OpenAI) was used to assist with the development, refinement, and debugging of custom Python scripts for spatial and transcriptional analyses. The authors reviewed the code, executed the analytical workflows, evaluated the outputs, and retained responsibility for data analysis and interpretation.

## Acknowledgements

We thank the wider members of the Bhardwaj laboratory at the Icahn School of Medicine at Mount Sinai for their scientific discussions, technical assistance, and support throughout this study. We are particularly grateful to Alan Soto and Shawn El Naggar of the Mount Sinai Biorepository and Pathology CoRE for their assistance with sample preparation and processing. We thank Amanda Burke and the Vizgen Field Applications Science team for technical guidance and support with MERFISH spatial transcriptomic profiling. We thank Ray O’Hara, Theresa Murphy, and Kenneth Murphy (Washington University in St. Louis) for their collaborative support during this project. Research reported in this publication was supported by the Flow Cytometry CoRE (RRID:SCR_027701) at the Icahn School of Medicine at Mount Sinai and by the National Cancer Institute of the National Institutes of Health under award number P30 CA196521. The content is solely the responsibility of the authors and does not necessarily represent the official views of the National Institutes of Health. We thank the RNA NanoCore at the Icahn School of Medicine at Mount Sinai for access to instrumentation and facilities supporting mRNA/LNP formulation, and characterization. We thank the Center for Comparative Medicine and Surgery at Mount Sinai and veterinary staff for their assistance with animal husbandry and care throughout the study. This work was funded by N. Bhardwaj’s seed fund from Tisch Cancer Institute, Department of Hematology and Oncology, Icahn School of Medicine at Mount Sinai, New York. R.W. Ward is supported by the American Cancer Society (PF-24-1320972-01-ET).

## Data availability

The datasets generated in this study and the associated spatial analysis code will be made available in appropriate public repositories upon publication. Repository accession numbers and links will be provided in the final manuscript. Data supporting the findings of this study are available to editors and reviewers upon request from the corresponding author.

## Authors’ Contributions

R.W. Ward: Conceptualization, methodology, software, validation, formal analysis, investigation, data curation, visualization, project administration, funding acquisition, writing–original draft, writing–review and editing. G. Mestrallet: Methodology, investigation. A. Houser: Methodology, investigation, formal analysis, data curation, writing–review and editing. X. Ge: Investigation. R. Mattiuz: Methodology. F. Rentzeperis: Investigation. E. Katzin: Investigation. A. Ananthanarayanan: Investigation. M. Merad: Resources. N. Vabret: Methodology, Resources. A. Ji: Methodology, Resources. S. Balan: Conceptualization, supervision, writing–review and editing. N. Bhardwaj: Conceptualization, resources, supervision, funding acquisition, writing–review and editing.

## Supplementary material

**Supp Figure 1.**
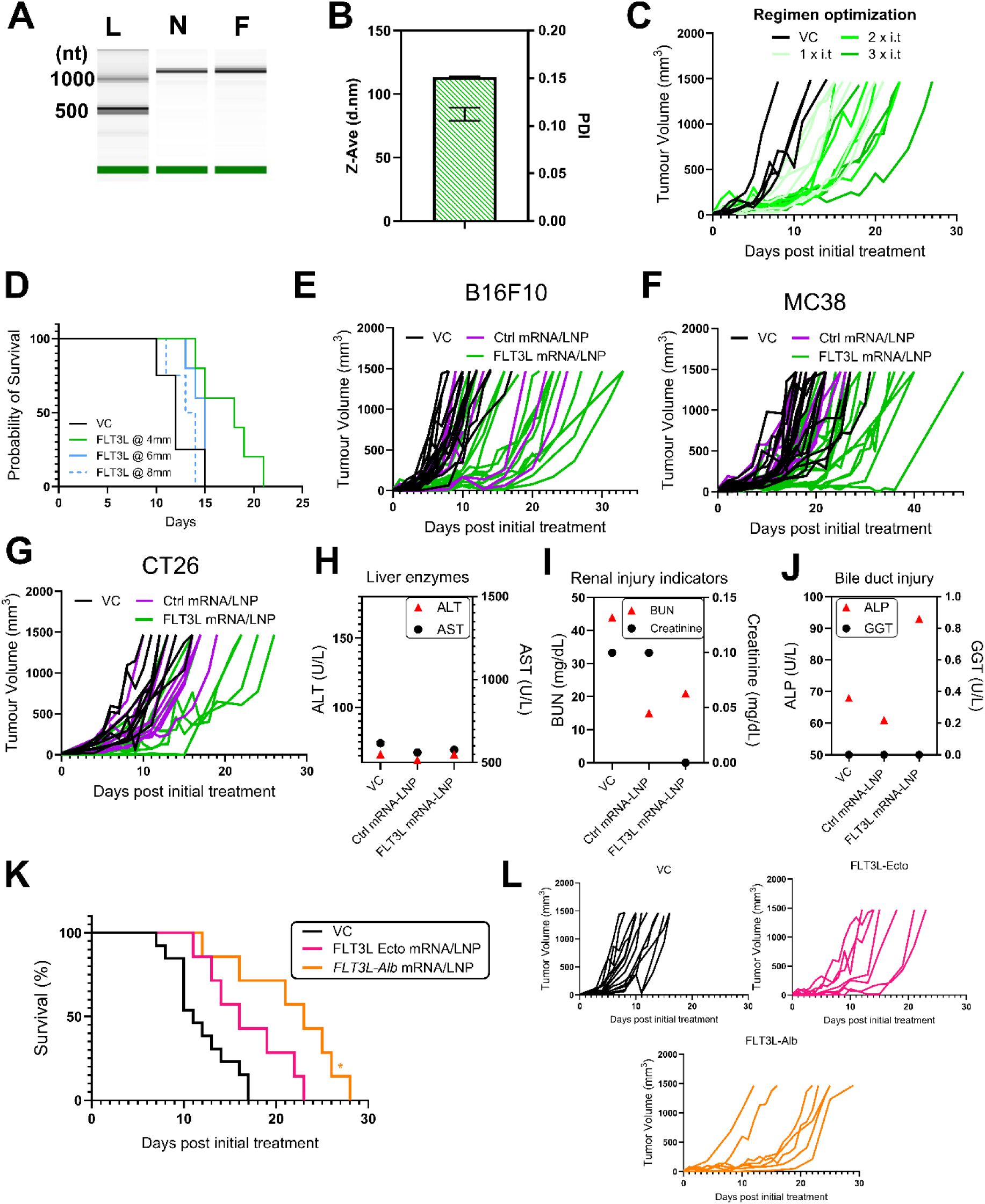
FLT3L material characterization, treatment conditions, tumor spider plots and serum chemistry. (A) Electrophoretic RNA quality-control image: L, ladder; N, noncoding control RNA; F, FLT3L RNA. Marked ladder sizes are in nucleotides. (B) FLT3L mRNA/LNP Z-average diameter and PDI. (C) Individual tumor trajectories from the one-, two-, and three-dose administration study. (D) Survival when FLT3L treatment was initiated at tumor diameters of 4, 6, or 8 mm. (E–G) Spider tumor growth plots for B16F10 (E), MC38 (F), and CT26 (G), corresponding to Figure 1D,F,E, respectively. Each line represents one mouse. (H-J) Serum chemistry results from treated mice (H) Alanine aminotransferase (ALT) and aspartate aminotransferase (AST) (I) Blood urea nitrogen (BUN) and creatinine. (J) Alkaline phosphatase (ALP) and gamma-glutamyl transferase (GGT), on separate axes. (K,L) Survival (K) and individual trajectories (L) after VC, FLT3L-Ecto mRNA/LNP, or FLT3L-Alb mRNA/LNP. Statistical analyses: (K) Kaplan–Meier survival curves were compared using the log-rank (Mantel–Cox) test, with pairwise comparisons between vehicle control (VC) and treatment groups.

**Supp Figure 2.**
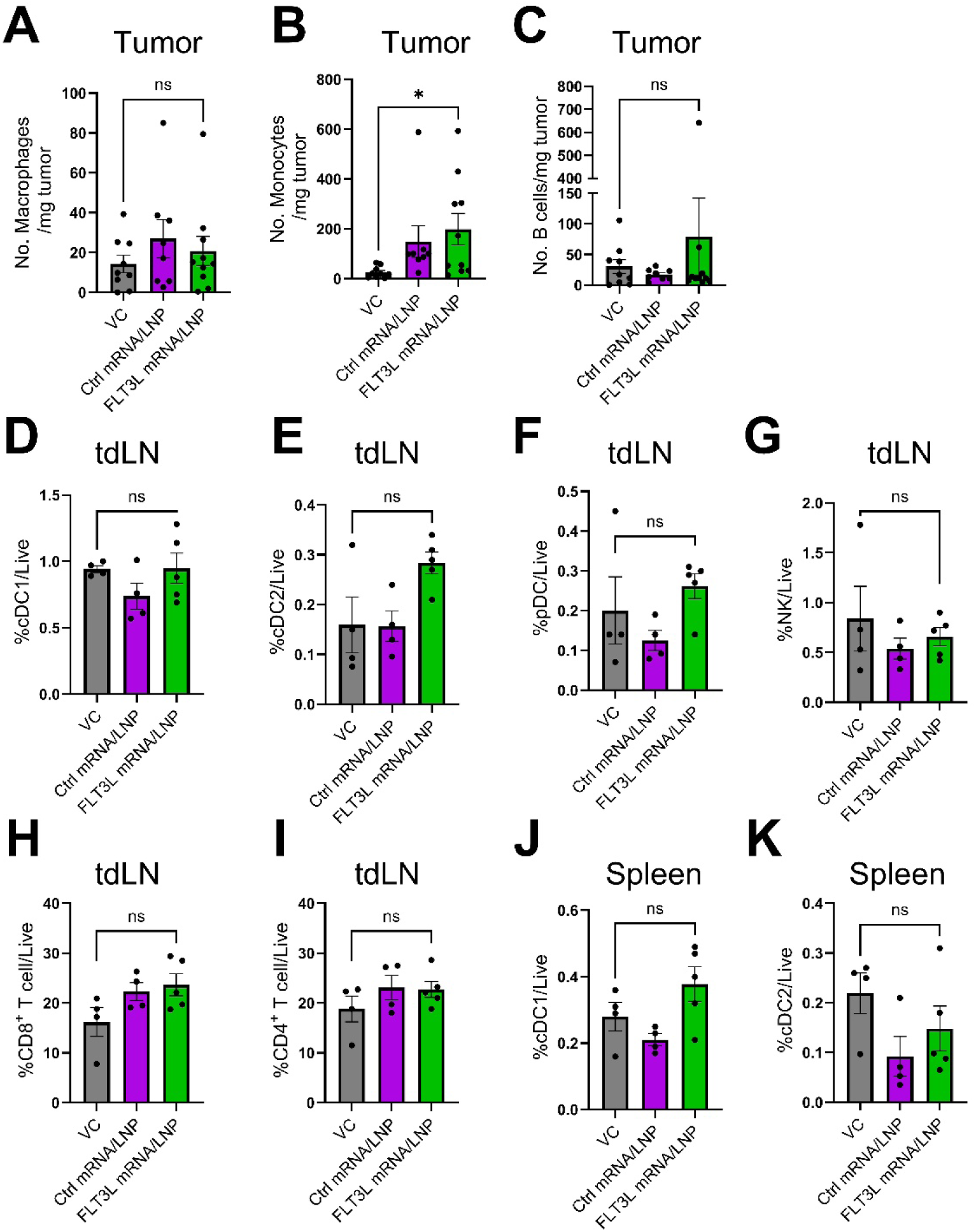
Extended tumor and peripheral immune profiling after intratumoral FLT3L mRNA/LNP. B16F10-bearing mice received VC, control mRNA/LNP, or FLT3L mRNA/LNP under the Figure 1C regimen. (A–C) Intratumoral macrophages (A), monocytes (B), and B cells (C), expressed as cells per mg tumor. (D–I) Frequencies among live tdLN cells of cDC1s (D), cDC2s (E), pDCs (F), NK cells (G), CD8 T cells (H), and CD4 T cells (I). (J,K) Splenic cDC1 (J) and cDC2 (K) frequencies among live cells. Statistical analyses: (A-K) The abundance of immune cells between treatment groups was compared using Kruskal Wallis test followed by Dunn’s multiple comparison. Each point represents one mouse. Data are presented as mean ± SEM. Statistical significance: P < 0.05, P < 0.01, P < 0.001, ns – not significant.

**Supp figure 3.**
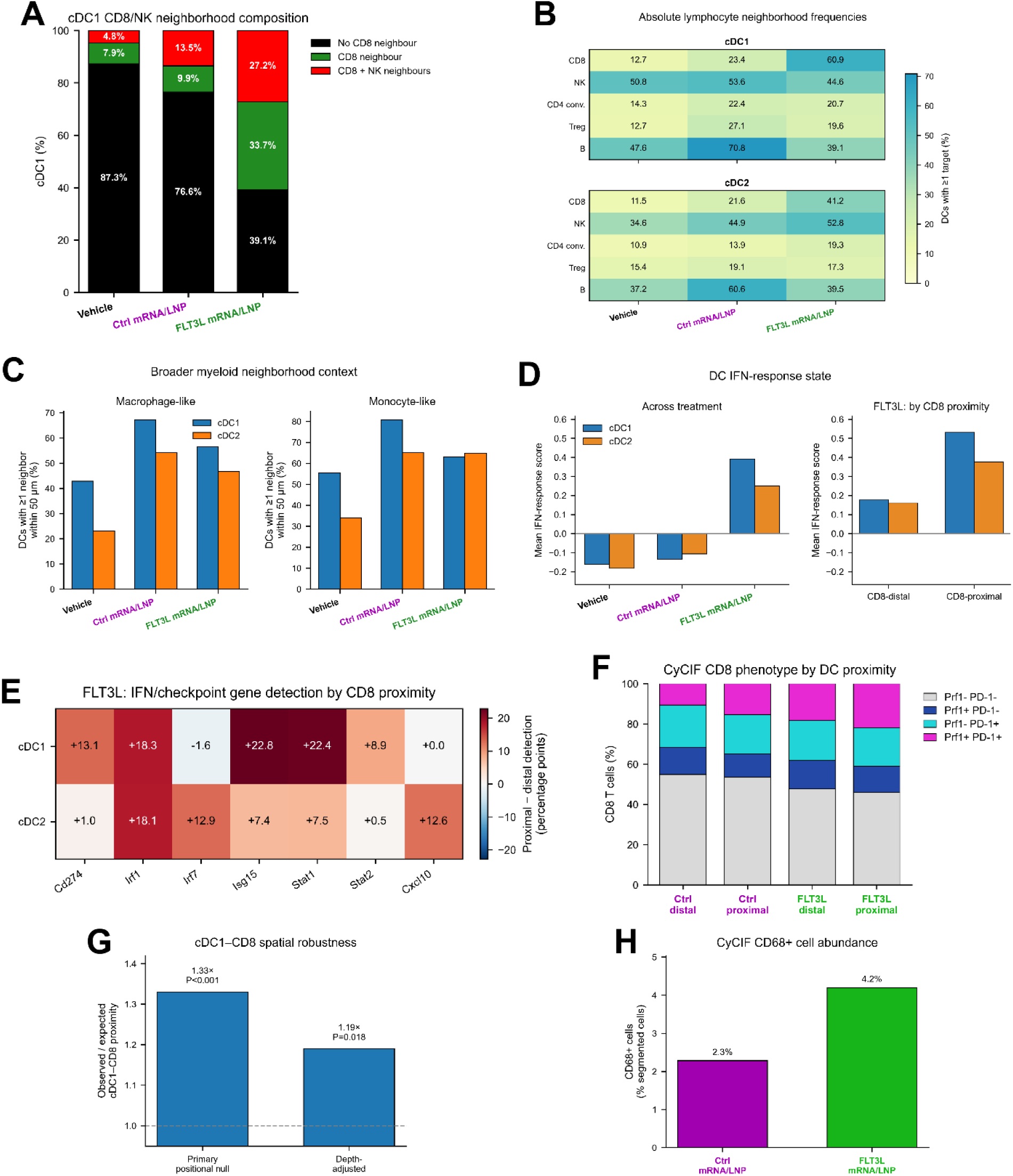
Extended spatial neighborhood and immune-state analyses. (A) Composition of cDC1 neighborhoods in vehicle control (VC), control mRNA/LNP (NC), and FLT3L mRNA/LNP (FL) B16 tumors. cDC1s were classified according to the presence of CD8⁺ T cells and/or NK cells within 50µm. Categories indicate cDC1s without a CD8⁺ T cell neighbor, with a CD8⁺ T cell neighbor but no NK-cell neighbor, or with both CD8⁺ T cell and NK-cell neighbors. (B) Absolute percentages of cDC1s and cDC2s with at least one indicated lymphocyte population within 50 µm, including CD8⁺ T cells, NK cells, conventional CD4⁺ T cells, regulatory T cells, and B cells. (C) Percentage of cDC1s and cDC2s with at least one macrophage-like or monocyte-like cell within 50 µm. (D) Mean IFN-response core scores in cDC1s and cDC2s across treatment conditions (left) and according to CD8⁺ T cell proximity within the FL tumor (right). The IFN-response core comprised *Irf1, Irf7, Stat1, Stat2,* and *Isg15*. Scores were standardized within each DC lineage. (E) Differences in detection frequency of the indicated IFN- and checkpoint associated transcripts between CD8-proximal and CD8-distal cDC1s and cDC2s in the FL tumor, expressed as percentage-point differences (proximal minus distal). Positive values indicate greater detection frequency in CD8-proximal cells. (F) Distribution of Prf1 and PD-1 expression among DC-distal and DC-proximal CD8⁺ T cells in control mRNA/LNP- and FLT3L mRNA/LNP-treated MC38 tumors, assessed by CyCIF. CD8⁺ T cells were classified as DC-proximal when located within 50 µm of a DC-like cell. (G) Robustness of cDC1–CD8⁺ T cell spatial enrichment in the FL tumor under the primary conventional-DC-position null model and following adjustment for distance from the tumor margin. (H) Frequency of CD68⁺ cells among all segmented cells in control mRNA/LNP- and FLT3L mRNA/LNP-treated MC38 tumors, assessed by CyCIF. Statistical analyses: (G) Observed/expected cDC1–CD8⁺ T cell spatial enrichment was assessed using 10,000 one-sided permutations of cDC1/cDC2 identities among fixed conventional DC positions. A separate depth-stratified permutation analysis restricted DC-lineage reassignment to cells within the same tumor-margin-depth stratum.

**Supp figure 4.**
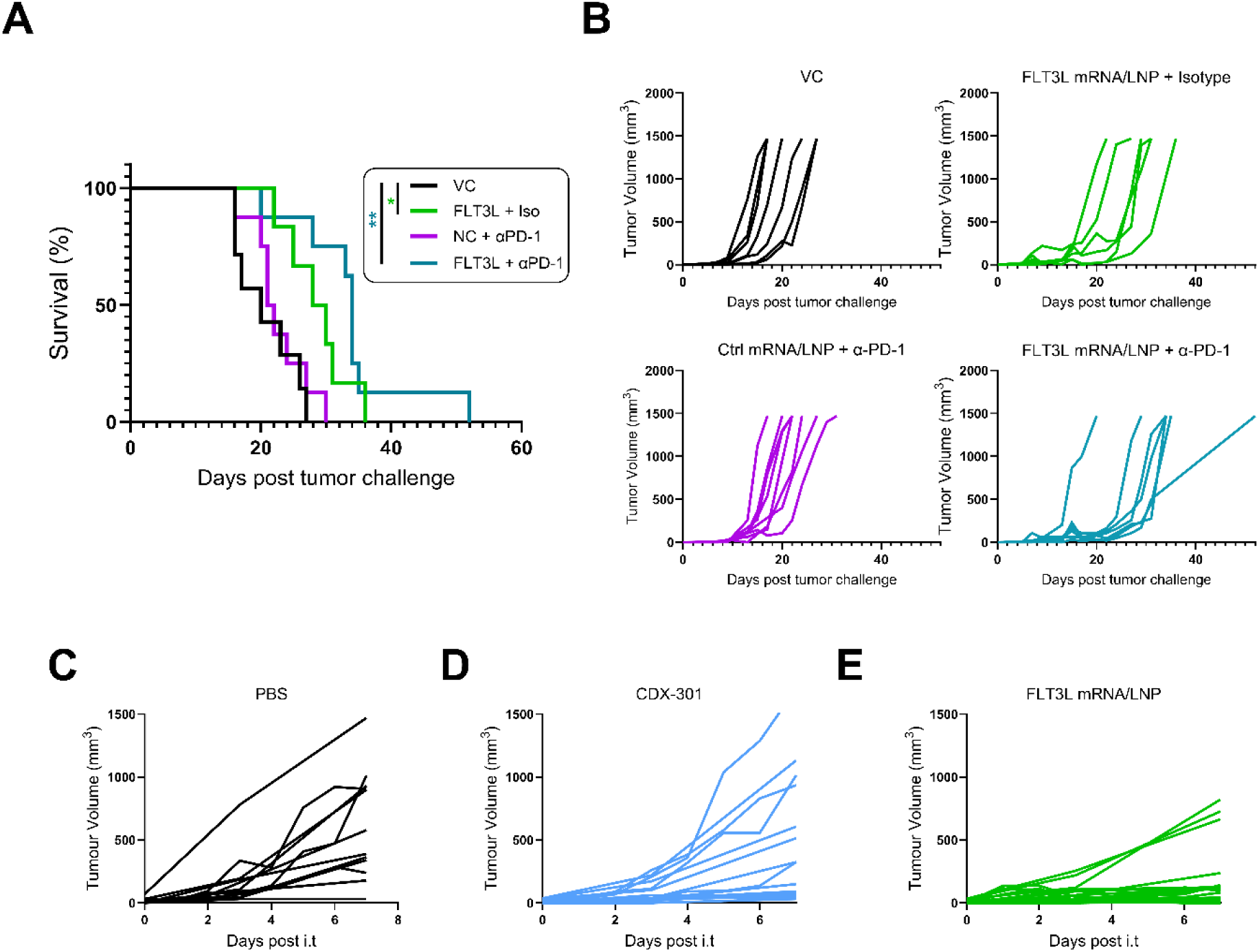
Immune checkpoint blockade (α-PD1) in combination FLT3L mRNA/LNP and iindividual spider tumor growth plots in the FLT3L mRNA/LNP and CDX-301 comparison. (A,B) Survival (A) and individual tumor growth spider plots trajectories (B) after VC, FLT3L mRNA/LNP plus isotype, control mRNA/LNP plus anti-PD-1, or FLT3L mRNA/LNP plus anti-PD-1. (C-E) Individual tumor volumes after PBS/VC (C), CDX-301 (D), or FLT3L mRNA/LNP (E). Each line represents one mouse. Statistical analyses: (A) Kaplan–Meier survival curves were compared using the log-rank (Mantel–Cox) test, with pairwise comparisons between vehicle control (VC) and treatment groups.

**Supp figure 5.**
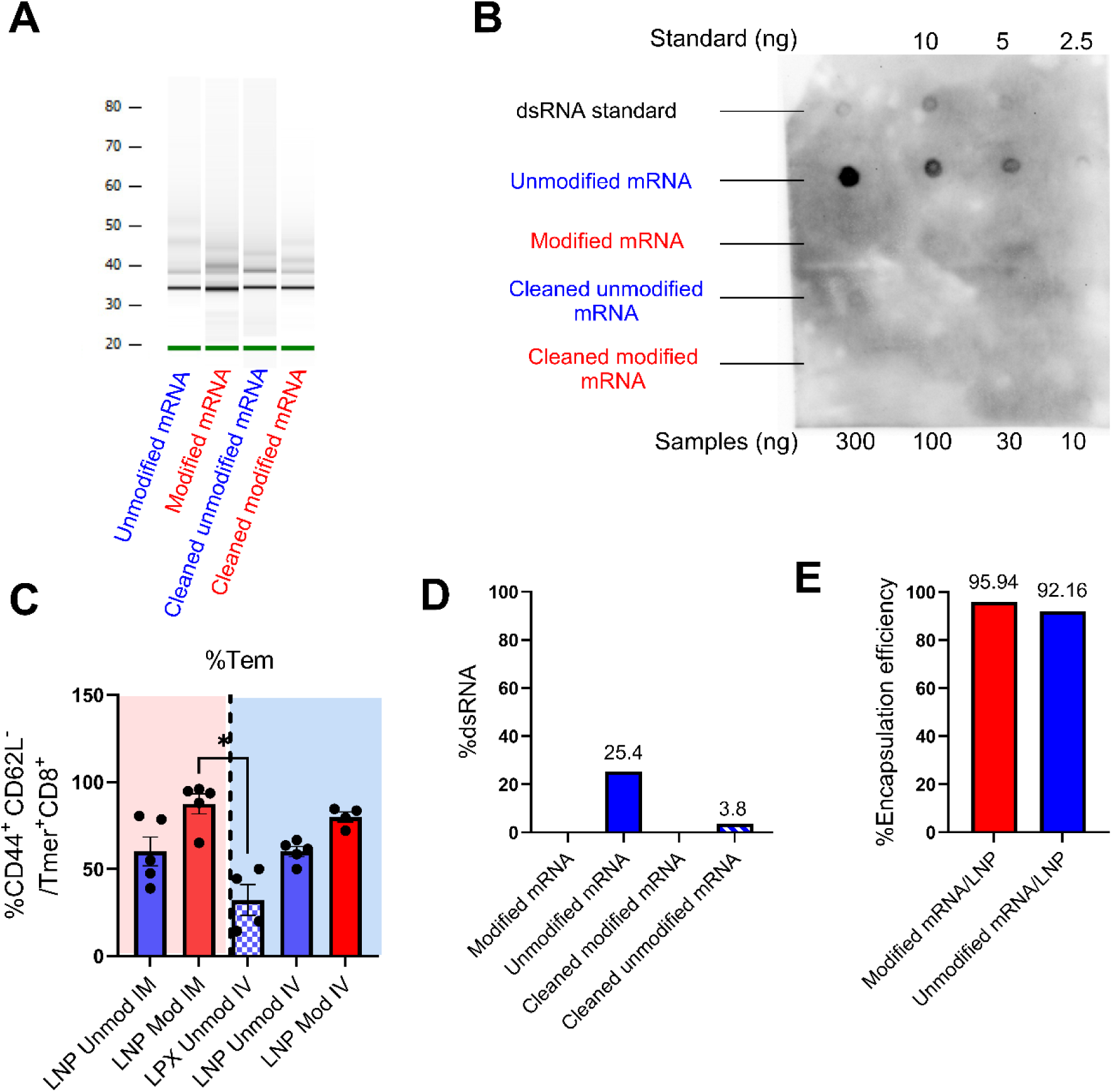
mRNA vaccine and formulation quality control. (A) Size QC of unmodified and m1Ψ-modified RNA before and after cleanup via Bioanalyzer. (B+D) J2 dot blot and dsRNA quantification of dsRNA standards (labelled 10, 5 and 2.5 ng) and RNA samples loaded at the amounts indicated (300, 100, 30 and 10 ng). (C) %Effector memory/Tetramer^+^ CD8^+^ across vaccination groups (E) Displayed RNA encapsulation efficiencies of modified and unmodified mRNA/LNP preparations. (C) The abundance of immune cells between treatment groups was compared using Kruskal Wallis test followed by Dunn’s multiple comparison.

**Supplementary table 1.** MERFISH gene panel.

| **Gene symbol** | **Ensembl transcript ID** | **Gene symbol** | **Ensembl transcript ID** | **Gene symbol** | **Ensembl transcript ID** |
|---|---|---|---|---|---|
| Wnt3 | ENSMUST00000000127 | Lrp6 | ENSMUST00000032322 | Il20rb | ENSMUST00000098458 |
| Ccl2 | ENSMUST00000000193 | Cd27 | ENSMUST00000032486 | Lef1 | ENSMUST00000098611 |
| Cdh1 | ENSMUST00000000312 | Ltbr | ENSMUST00000032489 | Sox2 | ENSMUST00000099151 |
| Ccl11 | ENSMUST00000000342 | Tnfrsf1a | ENSMUST00000032491 | Grem1 | ENSMUST00000099575 |
| Pdgfra | ENSMUST00000000476 | Sema4b | ENSMUST00000032754 | Ptn | ENSMUST00000101534 |
| Pdgfb | ENSMUST00000000500 | Klk7 | ENSMUST00000032955 | Dll4 | ENSMUST00000102517 |
| Sox9 | ENSMUST00000000579 | Cd19 | ENSMUST00000032968 | Il22ra1 | ENSMUST00000102546 |
| Ccl3 | ENSMUST00000001008 | Il4ra | ENSMUST00000033004 | Clec10a | ENSMUST00000102571 |
| Col6a1 | ENSMUST00000001147 | Dkk3 | ENSMUST00000033036 | Fap | ENSMUST00000102732 |
| Tbx21 | ENSMUST00000001484 | Lyve1 | ENSMUST00000033050 | Jak1 | ENSMUST00000102781 |
| Col1a1 | ENSMUST00000001547 | Itgax | ENSMUST00000033053 | Ifit3 | ENSMUST00000102825 |
| Cpa3 | ENSMUST00000001921 | Ilk | ENSMUST00000033182 | Icos | ENSMUST00000102827 |
| Cd3g | ENSMUST00000002101 | Mki67 | ENSMUST00000033310 | Cd3e | ENSMUST00000102832 |
| Axl | ENSMUST00000002677 | Il13ra1 | ENSMUST00000033418 | Rel | ENSMUST00000102864 |
| Tgfb1 | ENSMUST00000002678 | Cd40lg | ENSMUST00000033466 | Gata3 | ENSMUST00000102976 |
| Il17ra | ENSMUST00000002976 | Il2rg | ENSMUST00000033664 | Pecam1 | ENSMUST00000103069 |
| Irf3 | ENSMUST00000003284 | Gas6 | ENSMUST00000033828 | Stat3 | ENSMUST00000103114 |
| Cd79a | ENSMUST00000003469 | Angpt2 | ENSMUST00000033846 | Ccr7 | ENSMUST00000103134 |
| Comp | ENSMUST00000003659 | Col4a1 | ENSMUST00000033898 | Ikzf3 | ENSMUST00000103141 |
| Tgfb3 | ENSMUST00000003687 | Vegfc | ENSMUST00000033919 | Sema6d | ENSMUST00000103239 |
| Ccl24 | ENSMUST00000004936 | Ikbkb | ENSMUST00000033939 | Tnfrsf9 | ENSMUST00000105672 |
| Klf5 | ENSMUST00000005279 | Sfrp1 | ENSMUST00000033952 | Fblim1 | ENSMUST00000105784 |
| Igf1r | ENSMUST00000005671 | Ido1 | ENSMUST00000033956 | Irf7 | ENSMUST00000106023 |
| Kit | ENSMUST00000005815 | Fgl1 | ENSMUST00000034003 | Cxcr2 | ENSMUST00000106899 |
| Itgae | ENSMUST00000006101 | Ednra | ENSMUST00000034029 | Itga3 | ENSMUST00000107739 |
| Prg4 | ENSMUST00000006171 | Cx3cl1 | ENSMUST00000034230 | Il12a | ENSMUST00000107816 |
| Cdc20 | ENSMUST00000006565 | Ccl22 | ENSMUST00000034231 | Postn | ENSMUST00000107985 |
| Wnt10a | ENSMUST00000006718 | Ccl17 | ENSMUST00000034232 | Lgals9 | ENSMUST00000108268 |
| Ncr1 | ENSMUST00000006792 | Mmp10 | ENSMUST00000034488 | Nectin2 | ENSMUST00000108450 |
| Cdk4 | ENSMUST00000006911 | Mmp3 | ENSMUST00000034497 | Aldh3a1 | ENSMUST00000108716 |
| Tgfbr1 | ENSMUST00000007757 | Cd3d | ENSMUST00000034602 | Nfatc3 | ENSMUST00000109308 |
| Twist2 | ENSMUST00000007949 | Fez1 | ENSMUST00000034630 | Wnt7b | ENSMUST00000109424 |
| Bmp7 | ENSMUST00000009143 | Mcam | ENSMUST00000034650 | Jak3 | ENSMUST00000110012 |
| Ccl8 | ENSMUST00000009329 | Ldlr | ENSMUST00000034713 | Irf4 | ENSMUST00000110307 |
| G0s2 | ENSMUST00000009777 | Crabp1 | ENSMUST00000034830 | Hif1a | ENSMUST00000110461 |
| Wnt3a | ENSMUST00000010044 | Smad3 | ENSMUST00000034973 | Lgr4 | ENSMUST00000111037 |
| Mertk | ENSMUST00000014505 | Nt5e | ENSMUST00000034992 | Cd44 | ENSMUST00000111194 |
| Dll1 | ENSMUST00000014917 | Ccl5 | ENSMUST00000035938 | Mdk | ENSMUST00000111309 |
| Plxnd1 | ENSMUST00000015511 | S100b | ENSMUST00000036387 | Tlr7 | ENSMUST00000112161 |
| Cd83 | ENSMUST00000015540 | Il22ra2 | ENSMUST00000036564 | Entpd1 | ENSMUST00000112231 |
| Gzmb | ENSMUST00000015581 | Cd207 | ENSMUST00000037882 | Ltbp1 | ENSMUST00000112516 |
| Mcpt8 | ENSMUST00000015594 | Ackr1 | ENSMUST00000038227 | Pdcd1lg2 | ENSMUST00000112576 |
| Notch4 | ENSMUST00000015612 | Cxcl10 | ENSMUST00000038816 | Acvr1 | ENSMUST00000112599 |
| Lamb3 | ENSMUST00000016315 | Csf3 | ENSMUST00000038886 | Il13ra2 | ENSMUST00000112827 |
| Cd274 | ENSMUST00000016640 | Ccr3 | ENSMUST00000039171 | Cxcl12 | ENSMUST00000112871 |
| Il10 | ENSMUST00000016673 | Prdm1 | ENSMUST00000039174 | Cxcl9 | ENSMUST00000113093 |
| Cd68 | ENSMUST00000018918 | Tnn | ENSMUST00000039178 | Trem2 | ENSMUST00000113237 |
| Irf1 | ENSMUST00000019043 | Gjb6 | ENSMUST00000039380 | Kdr | ENSMUST00000113516 |
| Csf2 | ENSMUST00000019060 | Tnfsf9 | ENSMUST00000039490 | Rbpj | ENSMUST00000113865 |
| Cxcl16 | ENSMUST00000019064 | Thbs1 | ENSMUST00000039559 | Klf7 | ENSMUST00000114086 |
| Ccl4 | ENSMUST00000019074 | Acta2 | ENSMUST00000039631 | Nrp2 | ENSMUST00000114155 |
| Cd70 | ENSMUST00000019633 | Tox | ENSMUST00000039987 | Fzd7 | ENSMUST00000114246 |
| Arg1 | ENSMUST00000020161 | Batf | ENSMUST00000040536 | Il1rn | ENSMUST00000114487 |
| Il20ra | ENSMUST00000020185 | H2-Aa | ENSMUST00000040655 | Csf1r | ENSMUST00000115268 |
| Ifngr1 | ENSMUST00000020188 | Lif | ENSMUST00000040750 | Met | ENSMUST00000115443 |
| Egfr | ENSMUST00000020329 | Serpine1 | ENSMUST00000041388 | Sema6a | ENSMUST00000115449 |
| Lgr5 | ENSMUST00000020350 | Epgn | ENSMUST00000041516 | Nr3c1 | ENSMUST00000115567 |
| Wif1 | ENSMUST00000020439 | C3ar1 | ENSMUST00000042081 | Ctss | ENSMUST00000116304 |
| Il13 | ENSMUST00000020650 | Inhba | ENSMUST00000042603 | Ahr | ENSMUST00000116436 |
| Havcr2 | ENSMUST00000020668 | Mcpt4 | ENSMUST00000043249 | Fzd10 | ENSMUST00000117102 |
| Igfbp3 | ENSMUST00000020702 | Pvr | ENSMUST00000043517 | Il12rb2 | ENSMUST00000117441 |
| Sdc1 | ENSMUST00000020911 | Cldn5 | ENSMUST00000043577 | Ifnar1 | ENSMUST00000117748 |
| Ccl7 | ENSMUST00000021011 | Mitf | ENSMUST00000043637 | Ifnar2 | ENSMUST00000117836 |
| Plek2 | ENSMUST00000021544 | Lgr6 | ENSMUST00000044828 | Il23r | ENSMUST00000118364 |
| Arg2 | ENSMUST00000021550 | Tgfbi | ENSMUST00000045173 | Csf1 | ENSMUST00000118593 |
| Edn1 | ENSMUST00000021796 | Tgfb2 | ENSMUST00000045288 | Il33 | ENSMUST00000120388 |
| Pitx1 | ENSMUST00000021968 | Foxp3 | ENSMUST00000045566 | Gzmk | ENSMUST00000122399 |
| Fgf10 | ENSMUST00000022246 | Wnt4 | ENSMUST00000045747 | Fgfr2 | ENSMUST00000124096 |
| Plau | ENSMUST00000022368 | Fermt2 | ENSMUST00000045905 | Itga6 | ENSMUST00000126787 |
| Clu | ENSMUST00000022616 | Elane | ENSMUST00000046091 | Traf1 | ENSMUST00000129131 |
| Bmp1 | ENSMUST00000022693 | C1qa | ENSMUST00000046285 | Ifngr2 | ENSMUST00000130404 |
| Ednrb | ENSMUST00000022718 | C1qb | ENSMUST00000046384 | Apod | ENSMUST00000130560 |
| Acod1 | ENSMUST00000022722 | Dcbld2 | ENSMUST00000046663 | Itgav | ENSMUST00000131192 |
| Osmr | ENSMUST00000022746 | Igfbp2 | ENSMUST00000047328 | Nfkb1 | ENSMUST00000132668 |
| Sdc2 | ENSMUST00000022871 | Irf8 | ENSMUST00000047737 | Ccl19 | ENSMUST00000134240 |
| Itga5 | ENSMUST00000023128 | Dpp4 | ENSMUST00000047812 | Col12a1 | ENSMUST00000135009 |
| Hes1 | ENSMUST00000023171 | Mmp1b | ENSMUST00000047888 | Mx1 | ENSMUST00000135184 |
| Snai2 | ENSMUST00000023356 | Tlr4 | ENSMUST00000048096 | Mmp12 | ENSMUST00000138220 |
| Adipoq | ENSMUST00000023593 | Ppp1r14a | ENSMUST00000048187 | Axin2 | ENSMUST00000139682 |
| Pros1 | ENSMUST00000023629 | Ccr8 | ENSMUST00000048777 | Il4 | ENSMUST00000140684 |
| Il10rb | ENSMUST00000023691 | Trem1 | ENSMUST00000048782 | Mpo | ENSMUST00000143021 |
| Krt6a | ENSMUST00000023788 | Bmpr1a | ENSMUST00000049005 | Meg3 | ENSMUST00000143847 |
| Krt1 | ENSMUST00000023790 | Twist1 | ENSMUST00000049089 | Fermt1 | ENSMUST00000143981 |
| Krt79 | ENSMUST00000023799 | Sirpa | ENSMUST00000049262 | Mmp9 | ENSMUST00000144917 |
| Cxcl13 | ENSMUST00000023840 | Flt3 | ENSMUST00000049324 | Hells | ENSMUST00000145051 |
| Gzma | ENSMUST00000023897 | Vsig4 | ENSMUST00000050707 | Vwf | ENSMUST00000146264 |
| Cd4 | ENSMUST00000024044 | C5ar1 | ENSMUST00000050770 | Mfap5 | ENSMUST00000148517 |
| Nfatc4 | ENSMUST00000024179 | Il31ra | ENSMUST00000051756 | Il34 | ENSMUST00000154803 |
| Tnfrsf12a | ENSMUST00000024698 | Cxcr4 | ENSMUST00000052172 | Pi16 | ENSMUST00000155348 |
| Vegfa | ENSMUST00000024747 | Snai1 | ENSMUST00000052631 | Cd84 | ENSMUST00000155802 |
| C3 | ENSMUST00000024988 | Ar | ENSMUST00000052837 | Ppp3cb | ENSMUST00000159027 |
| Zeb1 | ENSMUST00000025081 | Fzd1 | ENSMUST00000054294 | Myc | ENSMUST00000159327 |
| Cdh2 | ENSMUST00000025166 | Ccr4 | ENSMUST00000054414 | Plxna1 | ENSMUST00000163139 |
| Tslp | ENSMUST00000025237 | Gjb2 | ENSMUST00000055698 | Igf2 | ENSMUST00000163148 |
| Tnf | ENSMUST00000025263 | Itga2 | ENSMUST00000056117 | Cd200 | ENSMUST00000163230 |
| Hbegf | ENSMUST00000025363 | Cxcr3 | ENSMUST00000056614 | Ccr6 | ENSMUST00000164411 |
| Smad4 | ENSMUST00000025393 | Cd151 | ENSMUST00000058746 | F13a1 | ENSMUST00000164727 |
| Smad2 | ENSMUST00000025453 | Itgb6 | ENSMUST00000059888 | Cdk6 | ENSMUST00000165117 |
| Fbn2 | ENSMUST00000025497 | Rcan1 | ENSMUST00000060005 | Cd276 | ENSMUST00000165365 |
| Pdgfrb | ENSMUST00000025522 | Ccdc80 | ENSMUST00000061050 | Ccr2 | ENSMUST00000165984 |
| Jak2 | ENSMUST00000025705 | Tgfbr2 | ENSMUST00000061101 | Klrk1 | ENSMUST00000168919 |
| Mlana | ENSMUST00000025719 | Itga1 | ENSMUST00000061673 | Ms4a1 | ENSMUST00000169159 |
| Fosl1 | ENSMUST00000025850 | Cd14 | ENSMUST00000061829 | Gata2 | ENSMUST00000170089 |
| Lrp5 | ENSMUST00000025856 | Ccr10 | ENSMUST00000062759 | Il12b | ENSMUST00000170513 |
| Mmp19 | ENSMUST00000026411 | Wnt5a | ENSMUST00000063465 | Thbs2 | ENSMUST00000170872 |
| Il23a | ENSMUST00000026449 | Cx3cr1 | ENSMUST00000064165 | Ccr5 | ENSMUST00000171579 |
| Col7a1 | ENSMUST00000026740 | Lrrc15 | ENSMUST00000064606 | Lifr | ENSMUST00000171588 |
| Ccr1 | ENSMUST00000026911 | Fgf7 | ENSMUST00000064794 | Odc1 | ENSMUST00000171737 |
| Nrp1 | ENSMUST00000026917 | Itgam | ENSMUST00000064821 | Cd8a | ENSMUST00000172321 |
| Il17a | ENSMUST00000027061 | Ackr3 | ENSMUST00000065587 | H2-K1 | ENSMUST00000172912 |
| Ikzf2 | ENSMUST00000027146 | Tnfaip6 | ENSMUST00000065927 | Nrxn1 | ENSMUST00000173222 |
| Ctla4 | ENSMUST00000027164 | Sox4 | ENSMUST00000067230 | Ltb | ENSMUST00000173600 |
| Cd28 | ENSMUST00000027165 | Adam10 | ENSMUST00000067880 | Ccn2 | ENSMUST00000176228 |
| Il1r1 | ENSMUST00000027241 | Top2a | ENSMUST00000068031 | Fgfr1 | ENSMUST00000178276 |
| Il1r2 | ENSMUST00000027243 | Ifng | ENSMUST00000068592 | Fzd6 | ENSMUST00000179165 |
| Stat4 | ENSMUST00000027277 | Timd4 | ENSMUST00000068877 | Flg | ENSMUST00000180308 |
| Des | ENSMUST00000027409 | Itgb4 | ENSMUST00000068981 | Xcr1 | ENSMUST00000182350 |
| Serpine2 | ENSMUST00000027467 | Gpc3 | ENSMUST00000069360 | Dst | ENSMUST00000183302 |
| Pdcd1 | ENSMUST00000027507 | Tpsb2 | ENSMUST00000069616 | Il6st | ENSMUST00000183663 |
| Rgs16 | ENSMUST00000027748 | S100a8 | ENSMUST00000069927 | Prrx1 | ENSMUST00000183691 |
| Xcl1 | ENSMUST00000027860 | Ppp3ca | ENSMUST00000070198 | Lamc2 | ENSMUST00000185356 |
| Dpt | ENSMUST00000027861 | Nkg7 | ENSMUST00000070518 | Mrgprx2 | ENSMUST00000186394 |
| Sele | ENSMUST00000027874 | Cebpb | ENSMUST00000070642 | Ccl20 | ENSMUST00000186832 |
| Batf3 | ENSMUST00000027943 | Ccnb1 | ENSMUST00000072119 | Il24 | ENSMUST00000187650 |
| Plxna2 | ENSMUST00000027952 | Cd40 | ENSMUST00000073707 | Lama3 | ENSMUST00000188815 |
| Rgs5 | ENSMUST00000027997 | Bmp4 | ENSMUST00000074077 | Fn1 | ENSMUST00000188894 |
| Tnfsf4 | ENSMUST00000028024 | Nfatc2 | ENSMUST00000074618 | Stat1 | ENSMUST00000189244 |
| Mrc1 | ENSMUST00000028045 | Osm | ENSMUST00000075221 | Col6a5 | ENSMUST00000190193 |
| Vim | ENSMUST00000028062 | Cxcl2 | ENSMUST00000075433 | Atf3 | ENSMUST00000195117 |
| Il2ra | ENSMUST00000028111 | Jag2 | ENSMUST00000075827 | Rorc | ENSMUST00000197040 |
| Notch1 | ENSMUST00000028288 | Pdgfa | ENSMUST00000076095 | Il6ra | ENSMUST00000197679 |
| Traf2 | ENSMUST00000028311 | Cxcl11 | ENSMUST00000077820 | Pth1r | ENSMUST00000198865 |
| Jag1 | ENSMUST00000028735 | Slitrk6 | ENSMUST00000078386 | Il6 | ENSMUST00000199183 |
| Pcna | ENSMUST00000028817 | Notch2 | ENSMUST00000079812 | Hgf | ENSMUST00000199581 |
| Bmp2 | ENSMUST00000028836 | Fcer1g | ENSMUST00000079957 | F3 | ENSMUST00000199997 |
| Hdc | ENSMUST00000028838 | Cdh3 | ENSMUST00000080797 | Crlf2 | ENSMUST00000200284 |
| Il1b | ENSMUST00000028881 | Krt17 | ENSMUST00000080893 | Selplg | ENSMUST00000201931 |
| Il1a | ENSMUST00000028882 | Col18a1 | ENSMUST00000081654 | Fgfr3 | ENSMUST00000202138 |
| Ccn5 | ENSMUST00000029188 | Dio2 | ENSMUST00000082432 | Pthlh | ENSMUST00000204197 |
| Trim33 | ENSMUST00000029444 | Cd47 | ENSMUST00000084838 | Il17rc | ENSMUST00000205208 |
| Cd2 | ENSMUST00000029456 | Isg15 | ENSMUST00000085425 | Cd33 | ENSMUST00000205503 |
| Sfrp2 | ENSMUST00000029625 | Stat2 | ENSMUST00000085708 | Mmp2 | ENSMUST00000211567 |
| Pdgfc | ENSMUST00000029652 | Adgre1 | ENSMUST00000086763 | Il12rb1 | ENSMUST00000212657 |
| Dkk2 | ENSMUST00000029665 | Col17a1 | ENSMUST00000086923 | Thy1 | ENSMUST00000213733 |
| Tnc | ENSMUST00000030056 | Jchain | ENSMUST00000087033 | Ackr2 | ENSMUST00000214340 |
| Pdpn | ENSMUST00000030317 | Bmpr2 | ENSMUST00000087435 | Tyk2 | ENSMUST00000214864 |
| Tnfrsf1b | ENSMUST00000030336 | Notch3 | ENSMUST00000087723 | Pdgfd | ENSMUST00000214892 |
| Edn2 | ENSMUST00000030384 | Col3a1 | ENSMUST00000087883 | Cxcr6 | ENSMUST00000216072 |
| Sema3c | ENSMUST00000030568 | Clec9a | ENSMUST00000088075 | Mmp11 | ENSMUST00000219728 |
| Csf3r | ENSMUST00000030673 | Col8a1 | ENSMUST00000089332 | Sfrp4 | ENSMUST00000221810 |
| Tnfrsf4 | ENSMUST00000030952 | Lgals1 | ENSMUST00000089377 | Pgf | ENSMUST00000223220 |
| Spp1 | ENSMUST00000031243 | Cd86 | ENSMUST00000089620 | Fst | ENSMUST00000223640 |
| Plac8 | ENSMUST00000031264 | Mmp14 | ENSMUST00000089688 | Il3ra | ENSMUST00000224163 |
| Cxcl5 | ENSMUST00000031318 | Itgb1 | ENSMUST00000090006 | Cxcl14 | ENSMUST00000224801 |
| Pf4 | ENSMUST00000031320 | Tfpi | ENSMUST00000090732 | Aldh1a1 | ENSMUST00000225337 |
| Ereg | ENSMUST00000031324 | Stat6 | ENSMUST00000092074 | Dsc1 | ENSMUST00000226115 |
| Areg | ENSMUST00000031325 | Col11a1 | ENSMUST00000092155 | Cma1 | ENSMUST00000226280 |
| Cxcl1 | ENSMUST00000031327 | Lyz2 | ENSMUST00000092163 | Il7r | ENSMUST00000228782 |
| Il31 | ENSMUST00000031389 | Mrgprb1 | ENSMUST00000094384 | Sox10 | ENSMUST00000230532 |
| Flt1 | ENSMUST00000031653 | Il11 | ENSMUST00000094892 | Cd80 | ENSMUST00000231716 |
| Hpgds | ENSMUST00000031982 | Igf1 | ENSMUST00000095360 | Adam17 | ENSMUST00000232107 |
| Tgfa | ENSMUST00000032066 | Etv1 | ENSMUST00000095767 | Epcam | ENSMUST00000234623 |
| Klrg1 | ENSMUST00000032207 | Tigit | ENSMUST00000096065 | Apcdd1 | ENSMUST00000236135 |
| Lag3 | ENSMUST00000032217 | Sell | ENSMUST00000097491 | Nfatc1 | ENSMUST00000236310 |
| Cd163 | ENSMUST00000032234 | Il1rl1 | ENSMUST00000097772 | Zeb2 | ENSMUST00000238346 |
| Cd69 | ENSMUST00000032259 | Il11ra1 | ENSMUST00000098132 | Mpz | ENSMUST00000238908 |
| Klrc1 | ENSMUST00000032270 | Col6a6 | ENSMUST00000098441 |  |  |

